# Quantifying replication dynamics and physiological changes in bacteria with ectopic origins

**DOI:** 10.64898/2026.12.02.770965

**Authors:** Florian G. Pflug, Samuel Hauf, Omar Moreno, Yohei Yokobayashi, Simone Pigolotti

## Abstract

In the wild, bacteria replicate their chromosomes starting from a single origin. Nevertheless, viable bacterial strains with additional ectopic origins of replication have been successfully engineered. Characterizing the genome replication program of these strains, and its consequence for cell physiology, is a crucial step to understand why multiple origins are not adopted by wild type bacteria. We introduce VeloGP, a broadly applicable algorithm for inferring detailed spatiotemporal genome replication programs from Marker Frequency Analysis data. VeloGP infers temporal velocity variations without prior assumptions about their shape, and separates them from location-dependent variations due to stalls at specific genomic sequences. We apply VeloGP to the study of *Escherichia coli* strains with ectopic origins of replication. This reveals a complex and repeatable temporal pattern of variations in fork velocity, which is associated with the number of active forks during the replication program. A theoretical model of dNTP supply and demand is in agreement with the observed pattern, supporting the idea that the variable demand of dNTPs from active forks is a leading cause of velocity variations. We further use VeloGP to quantify replisome stall durations and probabilities at highly transcribed genes and at the Tus*-Ter* replication fork trap. Finally, we use transcriptomics to measure the effect of gene dosage on expression. This procedure reveals broad classes of genes that respond to changes in dosage in qualitatively different ways. Our study quantitatively characterizes the physiology of *E. coli* strains with ectopic origins.

## 1 Introduction

The vast majority of bacterial genomes are organized in a single circular chromosome (Dicenzo and Finan, 2017). This chromosome contains a single origin of replication, placed at a well-defined genomic location. To replicate the genome, two large complexes called replisomes assemble at this origin and the resulting forks replicate the genome in opposite directions, effectively dividing the genome into a left and a right replichore. This architecture is in stark contrast with that of eukaryotes and archaea, which possess multiple origins of replication on each chromosome, many of which are activated stochastically (Bechhoefer and Rhind, 2012). The significance of the single origin and its specific location has sparked research on engineered *Escherichia coli* strains with ectopic origins of replication, i.e., origins of replication artificially introduced at abnormal chromosomal positions (Dimude et al., 2018; Ivanova et al., 2015; Milbredt et al., 2016; Skovgaard, 2025; Syeda et al., 2020; Wang et al., 2011). In some experiments, strains with ectopic origins have been reported to have a similar growth rate as the wild type (Wang et al., 2011), while others have found a drastic reduction of fitness in such strains (Ivanova et al., 2015). To our knowledge, strains with ectopic origins of replication have never been reported to have higher fitness than the wild type, suggesting that parallelizing bacterial genome replication does not confer a fitness advantage.

A main cause of fitness reduction are head-on collisions of transcription and replication machinery (Dimude et al., 2018; Ivanova et al., 2015; Syeda et al., 2020), in particular at highly expressed genes such as ribosomal RNA (*rrn*). Presumably for this reason, *rrn* genes are oriented in the same direction as DNA replication in wild type *E. coli*, thus preventing head-on collisions. This requirement is so stringent that strains with ectopic origins have been reported to undergo massive genome rearrangements that restored co-directionality of replication and transcription (Dimude et al., 2018). Another cause of fitness reduction relates to the Tus-*Ter* system, a mechanism that traps replication forks in bacteria such as *E. coli* to guarantee termination of replication in a defined region of the chromosome (Neylon et al., 2005). This system is highly efficient in vitro, while it has an efficiency on the order of 50% in vivo (Elshenawy et al., 2015). The Tus-*Ter* replication fork traps impose additional constraints on replication when ectopic origins are active (Syeda et al., 2020).

Marker Frequency Analysis (MFA) has been a primary experimental method to study the impact of ectopic origins (Dimude et al., 2018; Ivanova et al., 2015; Milbredt et al., 2016; Skovgaard, 2025; Syeda et al., 2020), and the replication program of genetically modified bacterial strains in general (Wendel et al., 2014). In MFA, a sample of an exponentially growing population is deep sequenced. The abundance of genome fragments at a certain location provides information on replication timing, with regions replicated early (closest to the origin(s) of replication) being the most abundant. MFA is primarily used as a qualitative method, for example, to assess whether a certain genetic region is replicated in a different way in a mutant compared to the wild type. However, quantitative information about the replication program can also be extracted from the deep sequencing data. For example, the relative frequency of two genomic loci provides a direct measure of replication speed, assuming a constant speed between the two loci (Pritchard and Zaritsky, 1970). This approach has been used to demonstrate that the replication speeds of all forks are substantially reduced when ectopic origins are active, likely due to a limitation in deoxynucleotide supply (Skovgaard, 2025). It has recently been realized that the assumption of constant speed between loci is not necessary and MFA can be used to infer continuous speed variations (Bhat et al., 2022; Huang et al., 2023; Pflug et al., 2024), including stochastic speed fluctuations (Bhat et al., 2022; Pflug et al., 2024). However, to avoid overfitting, existing studies postulate a specific functional form of the velocity, either piecewise constant (Huang et al., 2023; Skovgaard, 2025) or sinusoidal (Bhat et al., 2022; Pflug et al., 2024).

In this paper, we perform a detailed quantitative study of genome replication in *E. coli* strains with ectopic origins. To this aim, we develop a novel algorithm, VeloGP, able to infer continuous replication velocity variations without assuming a specific functional form. VeloGP encompasses the problem of overfitting by means of a technique from machine learning known as Gaussian processes (Rasmussen and Williams, 2006). We combine this tool with novel MFA data to resolve replication velocity in ectopic mutants at unprecedented resolution. Our results quantitatively support that competition among forks for dNTPs is a leading cause of velocity variations. We also use our algorithm to quantify the impact of stalling on the replication program of ectopic mutants. Finally, we study the effect of ectopic origins on the transcriptome and classify genes according to their dosage response.

## 2 Materials and Methods

### 2.1 Strains

The *E. coli* strains used in this study are wild-type *E. coli* K-12 MG1655 and the ectopic origin mutants JD1181 (Dimude et al., 2018) (*+oriX*), JD1203 (Dimude et al., 2018) (*+oriX -tus*), RCe504 (Ivanova et al., 2015) (*+oriZ*), and RCe567 (Ivanova et al., 2015) (*+oriZ -tus*). These strains were kindly provided by the lab of Christian Rudolph.

### 2.2 Growth media

The following growth media were used: **LB** (batch culture): LB Miller broth (Nacalai Tesque, Inc. (Kyoto, Japan)) supplemented with an additional 5 g/L yeast extract (Nacalai Tesque, Inc. (Kyoto, Japan)), 0.2% glucose, and 50 mM HEPES adjusted to pH 7.2 with NaOH. **M9+Tris** (batch culture): M9 mix (Sigma-Aldrich M6030 M9; 3 g/L KH_2_PO_4_, 0.5 g/L NaCl, 6.8 g/L Na_2_HPO_4_, 1 g/L NH_4_Cl) augmented with 240 mg/L MgSO_4_, 11 mg/L CaCl_2_, 2 g/L glucose, and 4 g/L Tris adjusted with HCl to pH 6.8. **M9+MOPS** (continuous culture): M9 mix (Sigma-Aldrich M6030 M9; 3 g/L KH_2_PO_4_, 0.5 g/L NaCl, 6.8 g/L Na_2_HPO_4_, 1 g/L NH_4_Cl) augmented with 240 mg/L MgSO_4_, 11 mg/L CaCl_2_, 2 g/L glucose, and 8.4 g/L MOPS adjusted with NaOH to pH 7.0. **P-free M9+MOPS** (continuous culture): 1.7 g/L KCl, 1.5 g/L NaCl, 5.6 g/L Na_2_SO_4_, 1 g/L NH_4_Cl, 240 mg/L MgSO_4_, 11 mg/L CaCl_2_, 2 g/L glucose, and 8.4 g/L MOPS adjusted with NaOH to pH 7.0. For all M9 media, stocks of MgSO_4_ (10x), CaCl_2_ (10x), and glucose (10x), as well as the remaining salts and buffer combined (5x; pH-adjusted), were prepared using MilliQ water and autoclaved. The final media were prepared by diluting these stocks into autoclaved MilliQ water. To obtain 1/ 20th P-reduced medium, P-free and normal M9+MOPS were mixed in a ratio of 19:1.

### 2.3 Batch MFA-seq

Batch cultivation was performed as described in (Bhat et al., 2022) for both LB and M9+Tris media. In brief, the medium was inoculated with a single colony and grown overnight at 37°C to a final OD_600_ exceeding 1.0 but well below saturation. This overnight culture was then diluted into 3 mL of fresh medium (to OD_600_≈ 0.01 for LB, 0.005 for M9) pre-warmed to the target temperature and incubated with agitation at 250 rpm. After about 5 – 6 doubling times, this pre-culture was diluted into 30 mL of fresh medium (to OD_600_ 0.02 for LB and OD 0.0025 for M9) to start the experiment. The culture was incubated with agitation at 250 rpm and the OD_600_ was measured twice per doubling time to estimate the growth rate. Cells were harvested for the exponential-growth sample once the OD_600_ reached a threshold (0.4 for LB, OD 0.2 for M9). The stationary sample was harvested once the OD stopped increasing (≈ 10 for LB, 1.5 for M9).

### 2.4 Continuous culture MFA-seq

Continuous culture experiments were performed using the Chi.Bio platform (Steel et al., 2020). Each reactor was filled with 20 mL of medium, left to warm to 37°C, calibrated to OD_650_ 0.0, and then inoculated with a single colony. The system was set to turbidostat mode with a target OD_650_ of 0.5. The optical density measured by the Chi.Bio platform is not directly comparable to the optical density measured in batch experiments (650 nm vs. 600 nm); the OD_650_ target of 0.5 was chosen to match OD_600_ ≈0.25 as measured by the spectrophotometer used for M9 batch culture experiments. The growth rate was continuously monitored by employing the “dithering” mode offered by the Chio.Bio platform, in which the culture is repeatedly allowed to grow to an OD_650_ of 0.55 before being diluted to 0.45. For each such “zigzag”, a growth rate was estimated from the slope of the growing portion. Cells were harvested for the exponential growth sample at least 7 – 10 doubling times after the growth rate stabilized. The average over the last 10 growth rate estimates before harvest was then used as the sample’s growth rate. To obtain a stationary sample, the remaining culture was placed in an incubator with agitation at 250 rpm and allowed to grow until the OD stopped increasing, then harvested again.

### 2.5 DNA extraction and sequencing

For both batch and continuous cultures, 4 ×1.5 mL aliquots were harvested in separate centrifuge tubes. The cells were pelleted by centrifugation for 30 – 60 seconds at 10,000 g. The supernatant was decanted and the pellet immediately placed in –80°C storage until DNA extraction. DNA was extracted from the frozen pellet using the Monarch Spin gDNA Extraction Kit (NEB #T3010) according to the manufacturer’s instructions. When necessary, multiple pellet samples taken from the same culture were combined during re-suspension. For LB samples, the incubation step at 37°C after adding the Tissue Lysis Buffer and Lysozyme (25 g/L) was skipped to minimize resumption of replication activity; instead, proteinase K was added immediately and the samples were incubated for 30 – 60 minutes at 56°C while vortexing repeatedly until clear. For M9 samples, NEBExpress T4 Lysozyme was used and the samples were incubated for 5 min at room temperature before the addition of proteinase K. After DNA extraction, the DNA was fragmented using a Covaris Ultrasonicator, prepared for sequencing using the PCR-free version of the NEBNext Ultra II DNA Library Prep Kit for Illumina, and sequenced (paired-end, 300 cycles, 150 bp per read) on the Illumina NovaSeq 6000 (LB samples) or Illumina NovaSeq X (M9 samples) platform. Exponential samples and their matching stationary reference samples were processed in the same batch and sequenced in the same run to prevent batch effects for affecting normalisation. The resulting library sizes were 20 – 25 million read pairs per sample for the 37°C LB samples and 45 – 55 million pairs per sample for the remaining samples, of which more than 98% mapped to the *E. coli* K-12 MG1655 genome.

### 2.6 RNA extraction and sequencing

1 mL RNA Lysis Buffer (NEB #T2012) was pre-mixed with 1.5 µL ERCC RNA Spike-In mix (Thermo Fisher #4456740). Cell pellets were re-suspended in 500 µL Tris-HCl Lysozyme solution (2 mg/mL, pH 8.5) at room temperature and incubated for 5 minutes. 100 µL RNA Lysis Buffer pre-mixed with ERCC Spike-In mix was added to a 1/10 aliquot (50 µL) of cell suspension and vortexed vigorously. RNA extraction was completed using the Monarch Total RNA Miniprep Kit (NEB #T2010) following the manufacturer’s instructions. After RNA extraction, rRNA was depleted using the NEBNext rRNA Depletion Kit (NEB #E7850). Libraries were prepared using the NEBNext Ultra II Directional RNA Library Prep Kit for Illumina, and sequenced on the Illumina NovaSeq 6000 platform (paired-end, 300 cycles, 150 bp per read). The resulting libraries contained 4 – 5 million read pairs per sample, of which more than 99% mapped to the *E. coli* genome.

### 2.7 Mapping read and computing abundances

Read pairs were mapped to the *E. coli* K-12 MG1655 reference genome (RefSeq *GCA_000005845*.*2*) using *bwa mem* (Li, 2013). The DNA abundance profile was then computed by averaging the fragment coverage (i.e. coverage spanning both reads of a pair) in each 1 kb window and dividing the coverage in each exponential sample by the coverage in the corresponding stationary sample to correct for sequencing bias. Regions with mapping difficulties were excluded. This was done by generating reads in silico with the same read and fragment lengths as the experimental data and running them through the read mapper. Regions from which reads failed to map back to their correct positions and regions to which reads were erroneously mapped were then flagged as non-mappable and removed. These steps are implemented in our MFA-seq pipeline available at https://github.com/oist/MFASeqPipeline.

### 2.8 RNA-seq analysis

RNA-seq reads were mapped using *bwa mem* (Li, 2013) to the *E. coli* K-12 MG1655 reference genome (RefSeq *GCA_000005845*.*2*) augmented with the ERCC spike-in sequences, and the number of read-pairs mapping to each gene was counted using *featureCounts* (Liao et al., 2014). Read pairs mapping to the wrong strand, having a mapping quality < 10, or having an unrealistic insert size were discarded. Differentially expressed (DE) genes between *+oriX* and *+oriZ* mutants respectively and the WT were called using a standard *edgeR* (Robinson et al., 2009) workflow (TMM normalization, dispersion estimation, exact test; TMM outperformed ERCC-based normalization). DE genes were then tested against dosage-adjusted WT levels using *glmQLFTest* to identify discordant genes; genes not DE compared to dosage-adjusted WT levels were labeled as concordant, over-expressed genes were labeled as amplified, and under-expressed genes as repressed. P-values were BH-adjusted and the false-discovery rate (FDR) threshold was set at 5%.

For a combined classification across both mutants, a gene-wise dosage response model log_2_ FC_*g,m*_ = *a*_*g*_+*β*_*g*_ log_2_ *q*_*g,m*_ was fitted with FC_*g,m*_ the expression fold-change of gene *g* in mutant *m* compared to the WT, *q*_*g,m*_ the DNA abundance change of gene *g* between mutant *m* and WT, *a*_*g*_ the base expression level of gene *g* and *β*_*g*_ the dosage response. Genes with a significant lack of fit of the dosage model (relative to a null model with strain-specific expression) were labeled as regulated. The rest were labeled as opposite if *β*_*g*_ < 0 differed significantly from 0, as buffered if *β*_*g*_ < 1 differed significantly from 1, as super-linear if *β*_*g*_ > 1 differed significantly from 1, as linear if *β*_*g*_ differed significantly from 0 but not from 1, and as undetermined otherwise. P-values were BH-adjusted and the false-discovery rate (FDR) threshold was set at 5%.

### 2.9 The VeloGP algorithm

VeloGP assumes that each origin of replication simultaneously launches two forks which proceed to replicate the genome in opposite directions. We call *x*_*i*_ (*t*) the position of the *i*-th fork, where the index *i* ranges from one to twice the number of origins. The dynamics of each fork are expressed by

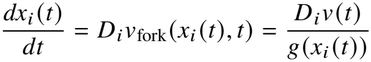

where *D*_*i*_ ∈ {+1, −1} is the direction of replication of the *i*-th fork, *v*_fork_ (*x, t*) is the absolute velocity of a fork at position *x* and at time *t, v* (*t*) encodes the temporal variations of the velocity, and *g* (*x*) is the stall factor. The stall factor is equal to one, except in pre-specified genomic loci *j* = 1, …, *M* in which *g* (*x*) = *g*_*j*_. A large value of *g*_*j*_ signals that the locus slows down or blocks replication (see extended discussion in the next subsection). The initial position *x*_*i*_ (0) represents the origin from which the fork is launched. We conventionally set *t* = 0 as the firing time of the earliest origin. For a fork firing at a later time Δ_*i*_ ≥0, *x*_*i*_ (*t*) = *x*_*i*_ (0) for 0 ≤*t* ≤Δ_*i*_, with Δ_*i*_ = Δ _*j*_ if the indices *i* and *j* correspond to two forks starting from the same origin.

Given the trajectories *x*_*i*_ (*t*) of all forks, the replication time *T* (*x*) at which a locus *x* is replicated is the minimum time at which *x* is reached by one of the forks, *T* (*x*) = min {*t*| *x*_*i*_ (*t*) = *x*}. The abundance *P* (*x*) of locus *x* in MFA-seq experiments is related to the replication time by

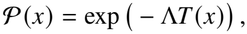

see (Pflug et al., 2024; Sueoka and Yoshikawa, 1965), where Λ is the population growth rate.

VeloGP estimates the velocity *v* (*t*), the values of stall factors *g*_*j*_, and one firing delay per origin from exponential-phase MFA-seq data (and an optional stationary reference sample) by maximizing posterior probability. Its inputs are the exponential growth rate, and sample and reference read counts for each genomic window (1 kb by default). It outputs the fitted *v* (*t*), *g*_*j*_, trajectories *x*_*i*_ (*t*) for all forks, the total duration *C* of one round of replication. It also outputs the baseline velocity *v*_0_, defined as the logarithmic average of *v* (*t*): 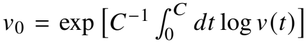. A key difference compared with previous methods Bhat et al. (2022); Huang et al. (2023); Pflug et al. (2024); Skovgaard (2025) is that the functional form of *v* (*t*) is not predefined, i.e. the fit of the function *v* (*t*) is non-parametric. VeloGP avoids over-fitting without constraining the shape of *v* (*t*) by using a Gaussian process prior (GPP), a technique from the field of machine learning (Rasmussen and Williams, 2006). This technique is combined with a LASSO-like prior on *g* (*x*). By default, the GPP prior uses a Mátern-3/2 covariance function with a time scale of 0.2 doubling times and a magnitude of 25% of expected velocity variations. These parameters can be adjusted if fitting higher-frequency variations is desired. For each of use, VeloGP is integrated into our MFASeqPipeline (https://github.com/oist/MFASeqPipeline) which covers all steps necessary to obtain velocity estimates from raw sequencing reads provided as a FASTQ file. The VeloGP model and algorithm are described in more detail in SI S1 *The VeloGP model and algorithm*.

### 2.10 Interpretations of the stall factor

Here we discuss the biological interpretations of the stall factor *g* (*x*). To fix the ideas, we consider a gene or a binding sequence made up of *l*_*s*_ bases, characterized by a certain value of the stall factor *g* (*x*) = *g*_*s*_ > 1. We assume that the sequence is sufficiently short that variations of *v* (*t*) while the replisome replicates the sequence can be neglected, and call *v*_*s*_ the value of the velocity at that time.

We first consider the standard interpretation implied by the VeloGP model, i.e., all forks in the population are slowed down by a factor *g*_*s*_. In this case, the time to replicate the sequence is *t*_*s*_ = *l*_*s*_*g*_*s*_ /*v*_*s*_, compared to *t*_*s*_^nostall^ = *l*_*s*_ /*v*_*s*_ if there was no stalling. This means that stalling induces a delay in replication equal to δ*t*_*s*_ = *l*_*s*_ (*g*_*s*_ −1) /*v*_*s*_. The resulting jump in DNA abundance distribution is expressed by 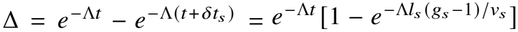, where *t* is the time at which the sequence is replicated.

We also consider an alternative interpretation in which stalling is stochastic and occurs with probability *p*. In this interpretation, we assume for simplicity that forks cannot recover from stalling; one could extend it to intermediate scenarios in which recovery occurs with a certain probability, and/or slowdown and irremediable stalling coexist. In this scenario, the DNA abundance distribution is a linear composition of two distributions, depending on whether stalling occurred in the replication program. The jump in the DNA abundance distribution in this case is given by 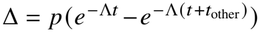, where *t*_other_ is the time needed for another fork to reach the stalling location. The fit in the standard interpretation can be translated in the alternative interpretation by matching the jump in the DNA abundance distribution. This argument leads to estimating the stalling probability as

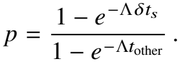

Imposing that the probability has to be less than or equal to one leads to condition *t*_other_ ≥δ*t*_*s*_ for this interpretation to be compatible with the data.

### 2.11 VeloMix extension of VeloGP to stochastic events

VeloMix, a variant of VeloGP, fits a mixture model to directly estimate the probabilities of firing failures and stalls for a combined list of *n* failure-prone origins and stall-prone sites. In VeloMix, failures and stalls are treated as stochastic events, in contrast to the deterministic approach of VeloGP. In this respect, VeloMix estimates the probabilities of these events in a more rigorous manner compared to the approach of the previous section, at the cost of increased computational requirements. VeloMix considers *n* possible failure/stall events. We introduce variables *e*_*i*_, equal to one if failure/stall event *i* occurs and zero otherwise, with 1 ≤*i*≤ *n*. We assume that each of these events occurs independently with unknown probability *p*_*i*_. Consequently, the joint probability of all the *n* events is expressed by *w*_*e*_ =Π _*i*_ [*p*_*i*_*e*_*i*_ + (1− *p*_*i*_) (1 −*e*_*i*_)], where in each factor only one of the terms is non-zero. Given the probabilities *p*_*i*_, the predicted DNA abundance is then *P* (*x*) = ∑_*e*_ *w*_*e*_ *P*_*e*_ (*x*), where the sum runs over all 2^*n*^ event patterns, and *P*_*e*_ (*x*) is the abundance predicted by the VeloGP model for pattern *e*. For events treated stochastically, the deterministic delays/stalls in VeloGP are set to zero (either Δ_*i*_ = 0 or *g* (*x*) = 1). Using a deterministic VeloGP fit as initial condition, VeloMix fits *p*_1_, …, *p*_*n*_ plus deterministic parameters *v* (*t*), *g*_*j*_ etc. (excluding *g*_*j*_ and firing delays for the origins/sites treated stochastically) by maximizing the posterior probability, similar to VeloGP.

## 3 Results

### 3.1 VeloGP reconstructs spatio-temporal replication programs

We developed the VeloGP algorithm to infer detailed variations in replication fork velocities in vivo from MFA-seq data (Fig. 1). In principle, fork velocities can be modulated in time, for example, due to varying cellular conditions, or in space, due to sequence-dependent effects or DNA traffic. VeloGP assumes that these two factors contribute to the absolute velocity as

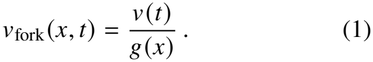

**Figure 1:**
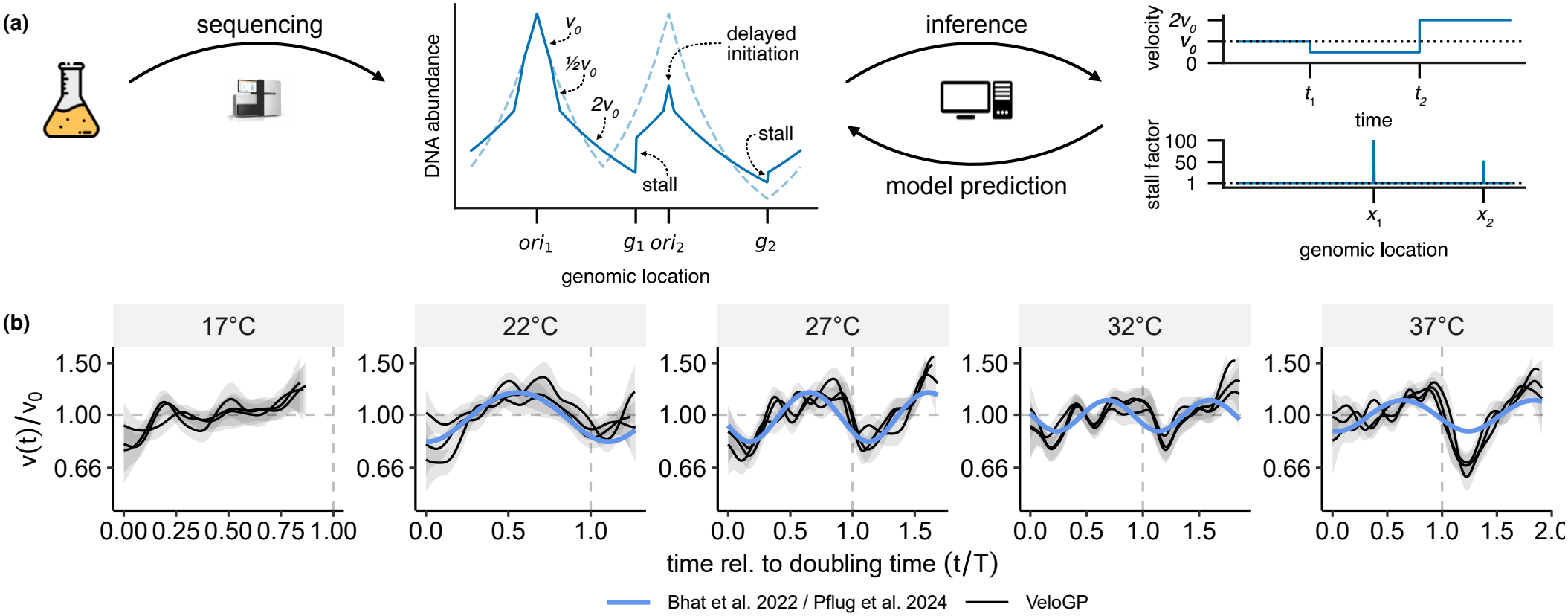
The VeloGP algorithm. **(a).** VeloGP infers the time-dependent fork velocity *v* (*t*) and the stall factor (i.e. slowdown due to replisome stalls) *g* (*x*) at pre-defined locations *x*_*i*_ by fitting a biophysical model of the replication process to MFA data. **(b)**. VeloGP estimates of *v* (*t*) vs. sinusoidal variations estimated by Bhat et al. (2022) and Pflug et al. (2024) for wild type *E. coli* growing at different temperatures.

Here, *v*_fork_ (*x, t*) is the absolute velocity of a fork at genomic coordinate *x* at time *t, v* (*t*) captures temporal variations of the velocity common to all forks, and *g* (*x*) is the stall factor, which quantifies location-dependent reduction of the velocity. We also define the baseline velocity *v*_0_ as the logarithmic average of *v* (*t*) over one round of replication. Putative sequences at which stalling may occur (such as ribosomal RNA genes and *ter* sequences) are prespecified. Outside of these sequences, we neglect stalling events, meaning that the stall factor is set to *g* (*x*) = 1, so that *v*_fork_ (*x, t*) = *v* (*t*). VeloGP estimates both *v* (*t*) and the values of the stall factor *g* (*x*) at the specified loci from each MFA-seq sample. It also returns the full trajectories *x*_*i*_ (*t*) for all forks *i*.

To validate VeloGP, we generated synthetic sequencing data from hypothetical single- and double-origin genomes, assuming different types of velocity variations (constant, increasing, decreasing, jumping, and oscillating) and sequence-dependent stalls. In all cases, VeloGP accurately recovers *v* (*t*) and stall-related delays of 50 – 500 seconds (SI Fig. S1).

For *E. Coli* K-12 MG1655, VeloGP confirms previously reported variations of fork velocity in (Bhat et al., 2022; Huang et al., 2023; Pflug et al., 2024). In particular, replication starts slowly and then gradually speeds up until the time of the next initiation event, when the velocity drops again (Fig. 1b). Since VeloGP does not restrict the functional form of velocity variations, it better resolves their shape compared to previous methods. The fork velocity tends to quickly drop whenever new replication rounds are initiated, and then recovers gradually over the course of the cell cycle (Fig. 1b). During this gradual recovery, VeloGP infers higher-frequency velocity variations, whose significance is unclear at the present time.

VeloGP can be directly applied to bacteria other than *E. coli*, including species with multiple chromosomes. We tested VeloGP on the *V. cholerae* data from Huang et al. (2023), and found that it recovers detailed velocity profiles (SI Fig. S4). In our first attempt, we noted that observed and fitted abundances for the WT deviated strongly around *oriC*, causing *v* (*t*) to be severely over-estimated. This was caused by an 182 kb inversion between two inverted *rrn* operons surrounding *oriC* in the WT strain used by Huang et al. (2023). This inversion is neither present in the reference genome of *V. cholerae* N16961 (*GCF_900205735*.*1*) nor seems to be described in the original publication. The artifact in the VeloGP fit disappeared upon suitably modifying the reference genome. This demonstrates that, by being based on a biophysical model, VeloGP can uncover issues that might remain undetected with other methods.

### 3.2 *E. coli* MG1655 ectopic origin mutants

To investigate the causes of fork velocity variations observed in wild type *E. coli*, we generated MFA-seq data for mutants containing one of two additional ectopic origins of replication. The ectopic origin is named *oriX* when placed on the left replichore and *oriZ* when placed on the right replichore (Dimude et al., 2018), see Fig. 2a. For each mutant, experiments were conducted in LB medium at 17°C (slow growth; no overlapping replication cycles) and 37°C (fast growth, overlapping replication cycles), and in M9 medium at 37°C (slow growth; no overlapping replication cycles). In M9, both *+oriX* mutants consistently failed to grow, likely because *oriX* is inserted into *pheA*, disrupting phenylalanine biosynthesis. We thus only show M9 results for *+oriZ* and *+oriZ -tus*. VeloGP was then used to estimate velocity variations and stall-related delays at rRNA genes and *ter* sites; plots of MFA-seq data and fitted VeloGP models are presented in Fig. S2.

**Figure 2:**
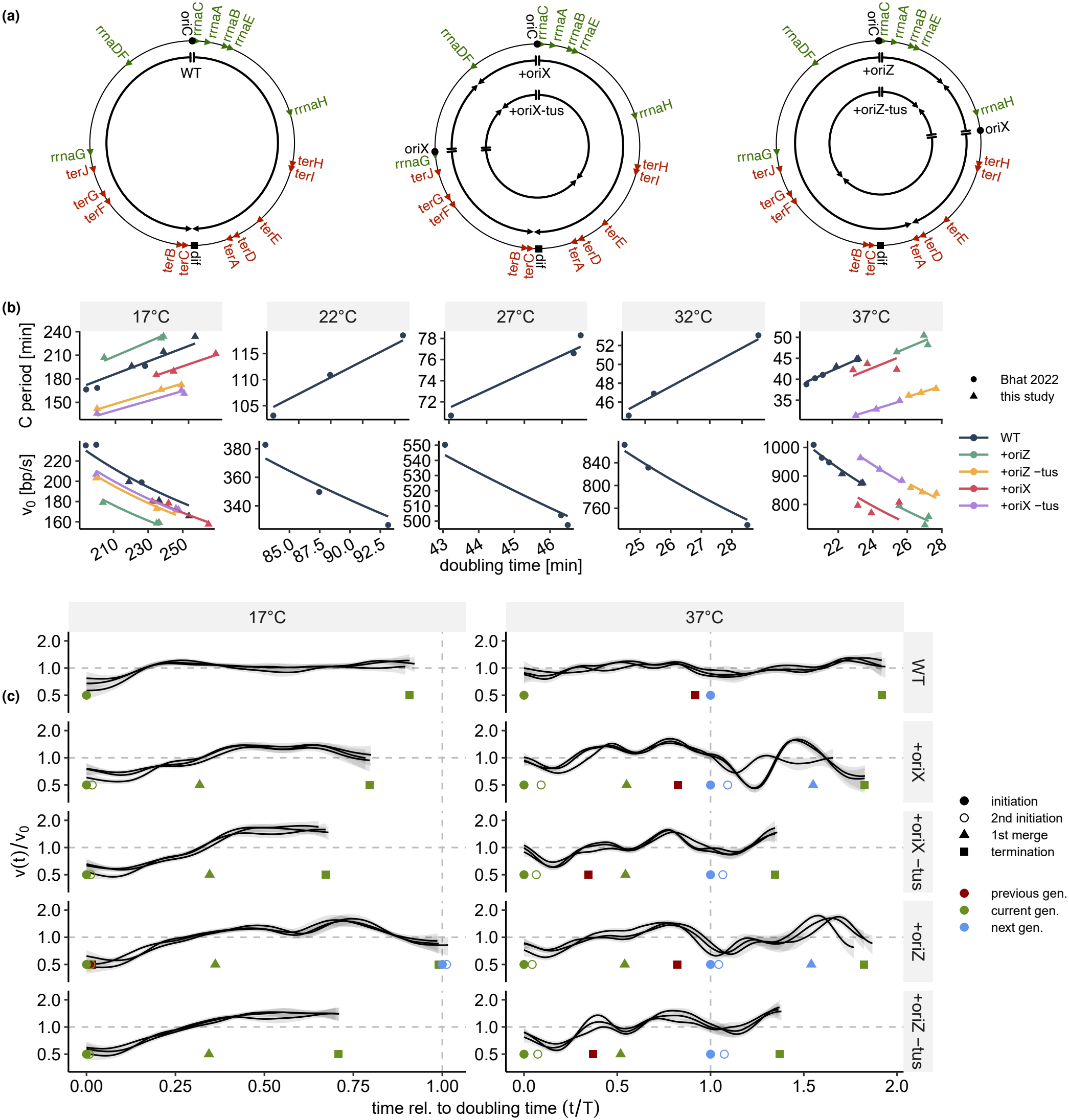
Replication timing and velocity *v* (*t*) in ectopic origin mutants. **(a).** Genomes of *E. Coli* K-12 MG1655 wild type and ectopic origin mutants *+oriX* (JD1181 (Dimude et al., 2018)), *+oriX -tus* (JD1203 (Dimude et al., 2018)) and *+oriZ* (RCe504 (Ivanova et al., 2015)), *+oriZ -tus* (RCe567 (Ivanova et al., 2015)). Outer circle shows the locations of origins (black dots), rRNA operons (green triangles; pointing in the direction of transcription) and *ter* sites (red triangles; pointing in the passing direction). Arrows depict the replichores; 2 for the wild type and 4 for mutants. In *+oriZ* and *+oriZ -tus, rrnaH* is replicated in the opposite direction of transcription. **(b)** Estimated length of *C* period and baseline fork velocity *v*_0_ vs. measured doubling time (points). Regression lines assume *C*∝ *T* and *v*_0_∝ 1 /*T*. **(c)**. Fork velocity *v* (*t*) relative to the baseline velocity *v*_0_. Grey ribbons indicate ±2 posterior standard deviations. Symbols below the velocity profiles shows initiation at *oriC* (dot, conventionally at *t* = 0) and *oriX/Z* (circle), merging of the first pair of forks (triangle), and termination (square). At 37°C, replication cycles overlap. In addition to the current (green) replication round, we also show the previous (red) and next (blue) rounds.

The addition of an ectopic origin on a replichore effectively splits it into three parts: two parts of about equal length extending from the two origins towards each other and one remainder part. Additionally, knocking out *tus* allows forks arriving from the ectopic origin to cross the terminus. This extends the length of the remainder replichore, shortens the longer opposite replichore that does not contain an ectopic origin, and thus reduces the duration of the *C* period (Figs. 2a).

### 3.3 Ectopic origins shorten the *C* period but not the doubling time

VeloGP computes the duration of the *C* period, i.e. the time to complete a single round of genome replication, from estimated fork trajectories. The *C* period can also be estimated directly from the abundance ratio at the origin and terminus (Bremer and Churchward, 1977). However, doing so precisely requires a procedure for smoothing abundance noise, a problem that is circumvented by VeloGP. As expected from the replichore lengths, the *C* period is significantly reduced for *+oriX -tus* and *+oriZ -tus* across all conditions (Fig. 2b and Table 1). The *C* period is also slightly reduced in mutants with an intact Tus-*ter* system under certain conditions (+oriX in LB at 17°C, +oriZ in LB at 37°C). This is likely an indirect effect caused by the effect of ectopic origins on fork velocities, even those replicating the unmodified replichore.

**Table 1:**
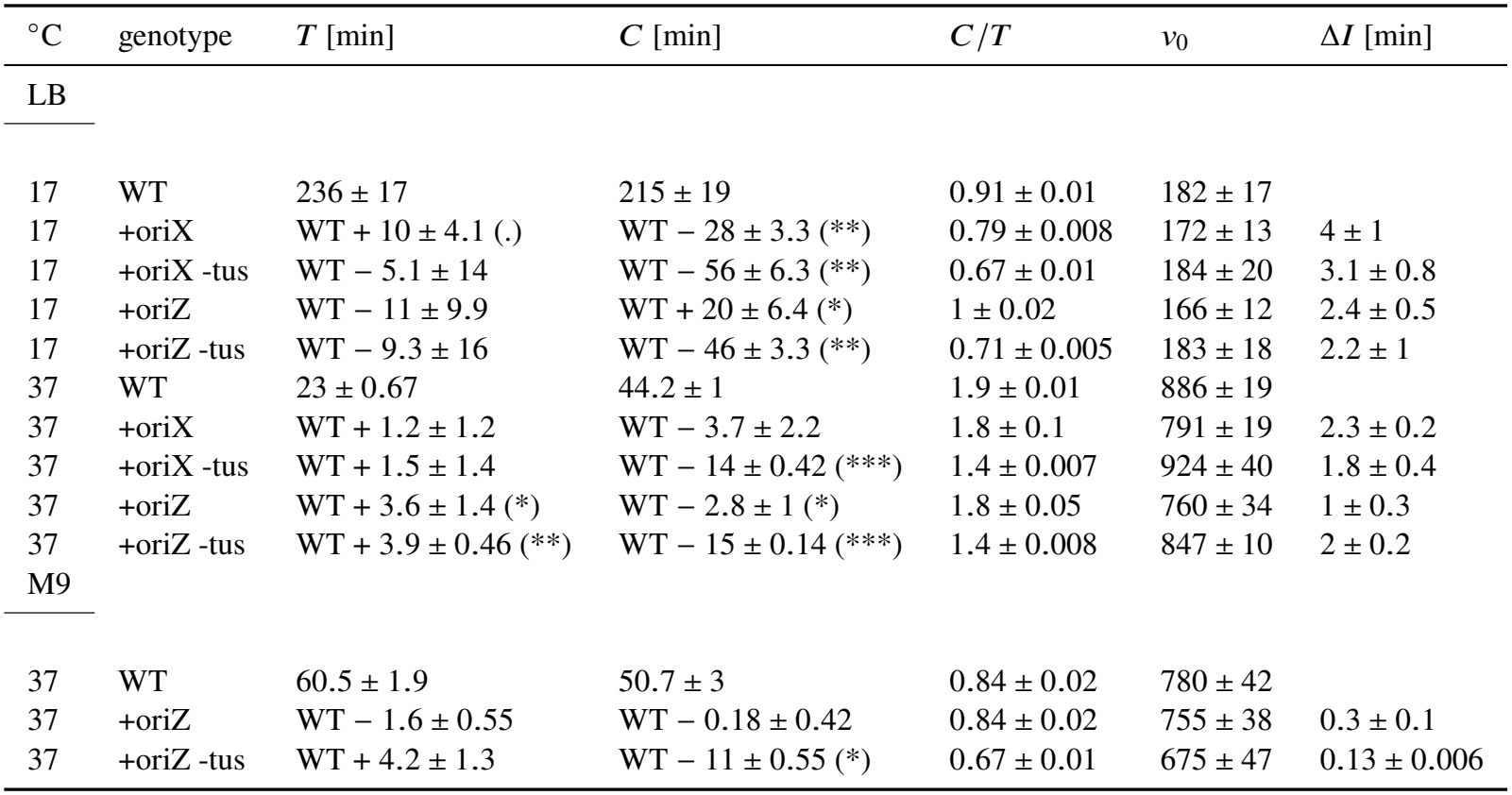
Replication timing. Doubling time *T*, length of *C* period, baseline velocity *v*_0_, and delay Δ*I* between initiation at *oriC* and *oriX/Z*. Statistically significant deviations of *T* and *C* from the wild type are marked ‘***’ (*p* ≤ 0.001), ‘**’ (*p* ≤ 0.01), ‘*’ (*p* ≤ 0.05), ‘.’ (*p* ≤ 0.1). P-values were computed using a paired t-test and account for the correlation of *C* and *T* by testing *C*/*T* (Fig. 2b).

| °C | genotype | *T* [min] | *C* [min] | *C*/*T* | *v*<sub>0</sub> | Δ*I* [min] |
|---|---|---|---|---|---|---|
| LB |  |  |  |  |  |  |
| 17 | WT | 236 ± 17 | 215 ± 19 | 0.91 ± 0.01 | 182 ± 17 |  |
| 17 | +oriX | WT + 10 ± 4.1 (.) | WT − 28 ± 3.3 (**) | 0.79 ± 0.008 | 172 ± 13 | 4 ± 1 |
| 17 | +oriX -tus | WT − 5.1 ± 14 | WT − 56 ± 6.3 (**) | 0.67 ± 0.01 | 184 ± 20 | 3.1 ± 0.8 |
| 17 | +oriZ | WT − 11 ± 9.9 | WT + 20 ± 6.4 (*) | 1 ± 0.02 | 166 ± 12 | 2.4 ± 0.5 |
| 17 | +oriZ -tus | WT − 9.3 ± 16 | WT − 46 ± 3.3 (**) | 0.71 ± 0.005 | 183 ± 18 | 2.2 ± 1 |
| 37 | WT | 23 ± 0.67 | 44.2 ± 1 | 1.9 ± 0.01 | 886 ± 19 |  |
| 37 | +oriX | WT + 1.2 ± 1.2 | WT − 3.7 ± 2.2 | 1.8 ± 0.1 | 791 ± 19 | 2.3 ± 0.2 |
| 37 | +oriX -tus | WT + 1.5 ± 1.4 | WT − 14 ± 0.42 (***) | 1.4 ± 0.007 | 924 ± 40 | 1.8 ± 0.4 |
| 37 | +oriZ | WT + 3.6 ± 1.4 (*) | WT − 2.8 ± 1 (*) | 1.8 ± 0.05 | 760 ± 34 | 1 ± 0.3 |
| 37 | +oriZ -tus | WT + 3.9 ± 0.46 (**) | WT − 15 ± 0.14 (***) | 1.4 ± 0.008 | 847 ± 10 | 2 ± 0.2 |
| M9 |  |  |  |  |  |  |
| 37 | WT | 60.5 ± 1.9 | 50.7 ± 3 | 0.84 ± 0.02 | 780 ± 42 |  |
| 37 | +oriZ | WT − 1.6 ± 0.55 | WT − 0.18 ± 0.42 | 0.84 ± 0.02 | 755 ± 38 | 0.3 ± 0.1 |
| 37 | +oriZ -tus | WT + 4.2 ± 1.3 | WT − 11 ± 0.55 (*) | 0.67 ± 0.01 | 675 ± 47 | 0.13 ± 0.006 |

Although the *C* period is usually shortened, the doubling time is always unchanged or increased, in agreement with previous experiments (Dimude et al., 2018; Ivanova et al., 2015). In particular, at 37°C, *+oriZ -tus* is characterized by the shortest *C* period, as well as the longest doubling time among the mutants tested.

For each temperature, the duration of the *C* period scales linearly with the doubling time *T*, while the estimated baseline velocity *v*_0_ scales linearly with 1 /*T* (Fig. 2b). These scaling relations are due to the fact that the time units of VeloGP are set by the growth rate, so that variations in *T* (or measurement errors in its estimate) are directly reflected in *C* and *v*_0_. The accuracy of the scaling relations in Fig. 2b implies that the main source of variability across replicates is the uncertainty on the growth rate, while the estimates made by VeloGP are highly repeatable.

We also estimate that ectopic origins fire later than *oriC* for all temperatures and ectopic origin mutants (Table 1). This delay is reflected in different heights of the peaks at *oriC* and *oriX/Z* in the MFA-seq data (SI Fig. S2). The estimated delay is most pronounced relative to the doubling time during fast growth (LB at 37°C) where it reaches up to 6% of the *C* period and 10% of the doubling time. At slower growth, the delay is about 1% – 2% of the doubling time or less.

Alternatively, the difference in peak heights between *oriC* and the ectopic origins could be explained by occasional failures of *oriX/Z* firing. VeloMix, a variant of VeloGP which accounts for such stochastic events, estimates that in fast growth up to 14% of *oriX* and up to 6% of *oriZ* initiation fail, whereas the failure rate in slow-growth is only 2% – 3% for either origin (SI Fig. S11).

### 3.4 Ectopic origins amplify velocity variations

VeloGP shows that ectopic origins amplify variations in fork velocity compared to the wild type, and that an increase/decrease of the number of forks is associated with a decrease/increase of fork velocities (Fig. 2c). At 17°C, both wild-type and mutants are characterized by a reduced velocity at the beginning of the replication process, which gradually increases until it reaches a plateau at about 20% of the doubling time. In the wild type, the plateau persists for the rest of the cell cycle. In the mutants, the velocity further increases once the first pair of forks merge (i.e. the short replichores are completed; green triangles) and the number of active forks drops. In most mutants, the velocity then again plateaus; the exception is *+oriZ* at 17°C, where it eventually drops again. In M9 medium at 37°C, both the *C* /*T* ratio (Table 1) and the velocity variations (Fig. S3a) are similar to LB at 17°C. In LB medium at 37^°^, we similarly observe velocity patterns which speed up and slow down as fork numbers decrease and increase, respectively. However, the pattern is more complex in this case, due to overlapping replication cycles.

Velocities are negatively correlated with fork concentrations in continuous culture (chemostat) experiments using M9+MOPS medium at 37°C (SI Fig. S3c). We used this platform to also test the effect of severely restricting phosphate availability (1/20 P compared to M9+MOPS; stationary OD reduced from ≈1.8 to ≈0.5). Although phosphorus makes up about 10% of the dry weight of DNA (Sterner and Elser, 2002), this restriction had little effect on the replication program. The length of the *C* period and the velocity pattern remained comparable to unmodified M9+MOPS medium, while the doubling time was increased about two-fold (SI Fig. S3c).

### 3.5 Velocity negatively correlates with fork concentrations, quantitatively consistent with dNTP competition

In *E. coli*, the pool of available deoxyribonucleotides (dNTs) at any instant is only a small fraction of the amount needed for a full replication cycle (Buckstein et al., 2008). This pool is continuously replenished by reduction of ribonucleotides (rNTs), a process catalyzed by ribonucleotide reductase (RNR). The dNT concentration is therefore determined by a balance between supply from RNR and demand from replication forks. RNR activity is increased by the binding of ATP and decreased by the binding of dATP to an allosteric regulation site (Jordan and Reichard, 1998; Nordlund and Reichard, 2006) (Fig. 3ab), providing a stabilizing mechanism for the dNT/rNT ratio. Finally, velocity of DNA polymerases (DNAPs) increases with dNT concentration in a manner well described by Michaelis-Menten kinetics (Bloom et al., 1997).

**Figure 3:**
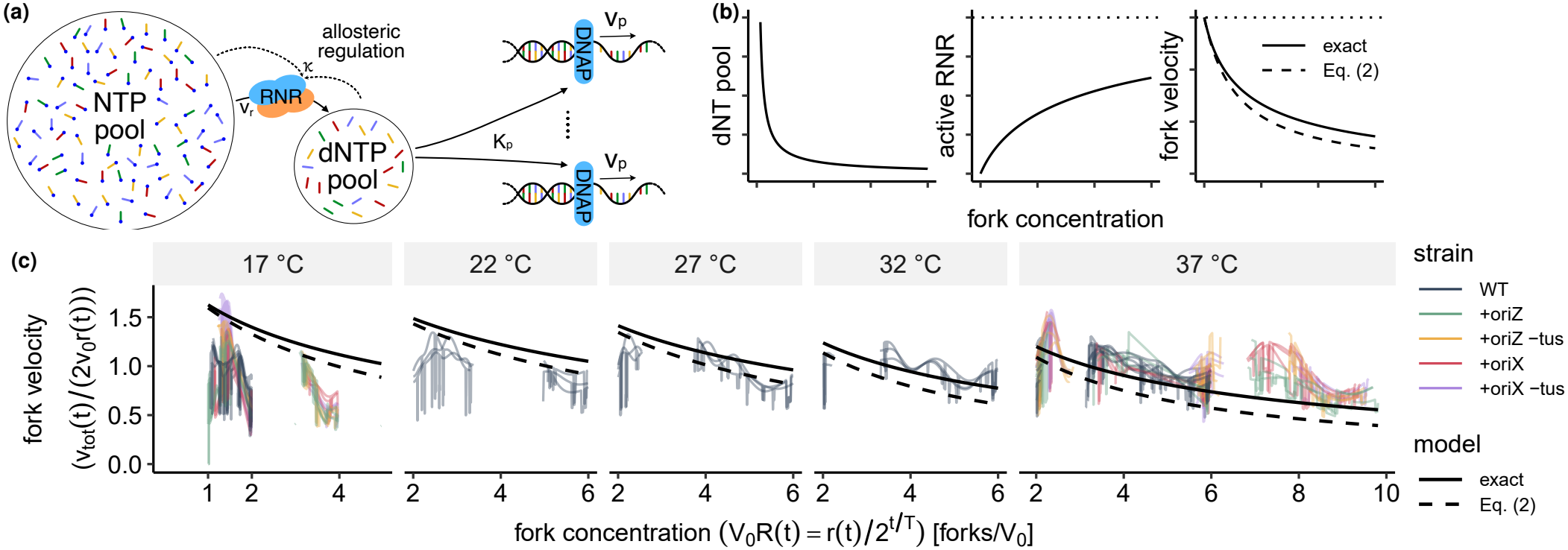
Relationship between dNT pool size, RNR activity and fork velocity. **(a).** Model of RNR and DNAP. Ribonucleotides (rNTs) and deoxyribonucleotides (dNTs) competitively bind the allosteric regulation site of RNR. Only RNR-rNT is enzymatically active and reduces rNTs to dNTs with velocity *v*_*r*_. dNTs are incorporated into the nascent strands by DNAPs, governed by Michaelis-Menten kinetics with constant *K*_*p*_ and velocity *v*_*p*_. Different flavors of rNTs and dNTs, and mono-, di- and tri-phosphates are not distinguished. The model is derived in S2 *RNR and Replication Kinetics*; we show exact predictions (Eqs. (S2.7), (S2.8)) and the approximation in Eq. (2). **(b)**. Predicted relationship between fork concentration and dNT pool size (left), fraction of active RNR (middle), and fork velocity (right). **(c)**. Observed and predicted relationship between fork velocity and fork concentration, expressed in dimensionless units by normalizing with the log-average velocity *v*_0_ and the inverse initiation volume 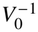, respectively. Parameters are: Ratio κ = 10^−3^ of dNT vs. rNT dissociation constants at the RNR regulation site; reaction velocity *v*_*r*_ = 7 NT/s per RNR complex; Michaelis-Menten constant *K*_*p*_ = 10 µM; and maximal velocity 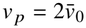 of DNAPs, where 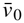 is the median across WT LB replicates at each temperature. The cell volume is assumed to be *V* (*t*) = *V*_0_2^*t*/*T*^ with the initiation volume *V*_0_ = 1 µm^3^ = 10^−15^ L. If cells divide before the end of the replication program, *V* (*t*) represents the total volume of both daughter cells. We assume constant concentrations *B* = 5 mM for rNTs and 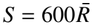 for RNR, where 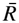 is the average fork concentration during a cell cycle of the WT at the given temperature (Table S1).

We incorporated these observations into a theoretical model, that predicts a quantitative relationship between fork velocity and fork concentration. At steady state and assuming a large rNT pool and sufficient excess RNR capacity, the average fork velocity is approximately expressed by the Michaelis-Menten relationship

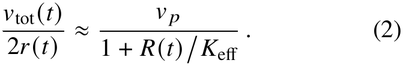

Here, *v*_tot_ (*t*) = 2Σ_*i*_ *v*_fork_ (*x*_*i*_ (*t*), *t*) is the total strand elongation rate across all active forks (considering that each fork elongates two strands) and *r* (*t*) is the number of active forks, so that the left-hand side of Eq. (2) represents the average velocity per fork. On the right-hand side, *v*_*p*_ is the maximal velocity of a DNA polymerase, *R* (*t*) = *r* (*t*) / *V*(*t*) is the fork concentration with *V* (*t*) the cell volume, and *K*_eff_ is the effective Michaelis-Menten constant of the reaction. This effective constant is expressed by *K*_eff_ = *v*_*r*_ *S*κ*B* /2*v*_*p*_*K*_*p*_ in terms of the Michaelis-Menten constant *K*_*p*_ and maximal velocity *v*_*p*_ of DNAPs, the rNT pool size *B*, the RNR concentration *S*, and the ratio κ = *K*_*i*_/*K*_*a*_ between the dissociation constants *K*_*i*_, *K*_*a*_ of dATP and ATP at the allosteric regulation site of RNR, respectively. See SI S2 *RNR and Replication Kinetics* for a derivation.

The relationship between fork concentration and velocity per fork predicted by this model matches the observed data well (Fig. 3c) for biologically realistic parameter choices. This agreement supports competition among forks for a shared nucleotide pool as a likely cause for temporal variations of fork velocity.

### 3.6 Replication-transcription conflicts and stalls

We now use VeloGP to quantify the outcome of replication – transcription conflicts and interactions between forks and the Tus-*ter* system. Our list of potential stall-prone sites includes rRNA operons *rrnaA-G* and *ter* sites *terA-J*. These sites are commonly associated with kinks in DNA abundance plots (Figs. S2).

VeloGP infers that the slowdown induced by rRNA operons is rather modest in WT (on the order of 2% of the *C* period or less per sequence, see Fig. 4). In *oriZ* mutants, stalls of around 3 – 15 % of the *C* period are detected at rRNA operon H (Fig. 4 and Table S3). Since *rrnaH* is replicated in the opposite direction compared to the wild type in *+oriZ* (Fig. 2a), this delay is likely due to conflicts between replication and transcription.

**Figure 4:**
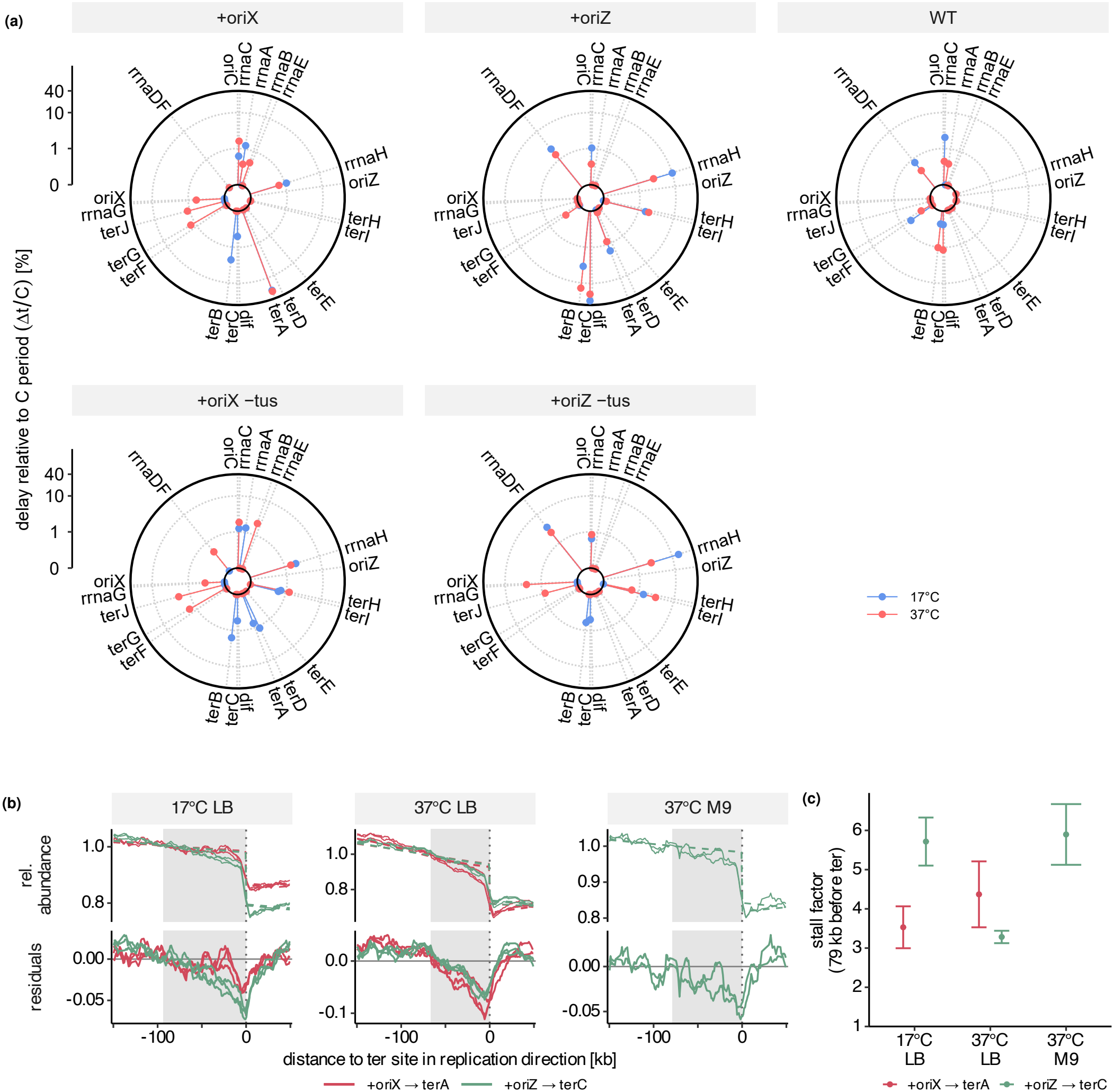
Replication stalls at rRNA genes and ter sites. **(a).** Delay in percent of the *C* period in LB medium at 17°C and 37°C as estimated by VeloGP. For *+oriZ* and *+oriZ -tus*, rRNA operon *rrnaH* is replicated opposite to its transcription direction (see Fig. 2a). Figure shows the mean delay across 3 replicates if all are positive, otherwise zero. **(b)**. (top). Observed (solid line; 10 kb running average) and predicted (dashed line) DNA abundance leading up to the first blocking *ter* site encountered by forks launched from ectopic origins. Abundances of each sample are relative to the average fitted abundance up to the *ter* site, so that curves are easier to compare. (bottom). Observed minus predicted abundance. Grey areas mark the 79 kb region before the *ter* site where predicted and observed abundance systematically deviate. **(c)**. Stall factor estimated for the 79 kb region leading to *ter* sites.

Estimates of the delays at *ter* sequences match expectations as well. VeloGP infers limited delays induced by *ter* sequences in WT (Fig. 4), presumably because in WT termination occurs naturally within the replication fork trap. In contrast, for ectopic mutants with an unaltered Tus-*ter* system, VeloGP infers the longest delays (10% of the *C*-period or more, Fig. 4 and Table S3) at strong *ter* sites that are non-permissive for forks launched from the ectopic origin, i.e., *terA,D* for *+oriX* and *terB,C* for *+oriZ* (Fig. 2a). As expected, such substantial delays are not found in the *tus* mutants (Fig. 4).

We also observe a noticeable systematic deviation between observed DNA abundance and the prediction of VeloGP (Fig. 4b) starting about 79 kb upstream of non-permissive *ter* sites in the *+oriX* and *+oriZ* strains. The estimated slowdown in these regions is in the range of 3× to 6× when including them as potential stall sites for VeloGP. This result suggests that forks start to slow down before reaching a non-permissive *ter* site (Fig. 4c), potentially explaining why VeloGP predicts such large delays at such sites. A detailed analysis of this phenomenon is left for a future study.

We remark that VeloGP models “stall” as a slowdown of forks when replicating certain genomic sequences. While this interpretation is appropriate for highly transcribed genes, stalling at *ter* sequences is a more stochastic event, in which forks can either pass the sequence unaffected, temporarily stall, or be irremediably blocked with certain probabilities (Elshenawy et al., 2015). We developed a theory to estimate blocking probabilities at *ter* sites from the stall factors inferred by VeloGP (see Methods). This alternative interpretation is based on the simplifying assumption that forks either pass the *ter* site without being affected by it, or are irremediably blocked; this seems to largely match experimental observations (Elshenawy et al., 2015). Estimating the blocking probability via the stochastic model of VeloMix leads to very similar results (SI Fig. S11).

Consistent with expectations, VeloGP predicts that the main effect of stalling is concentrated at some of the strongest sequences *terA, terB*, and *terC* (Duggin and Bell, 2009; Moreau and Schaeffer, 2012), see Table 2. However, it predicts that some of these sequences have a very high probability of blocking forks, in contrast to literature (Duggin and Bell, 2009; Elshenawy et al., 2015).

**Table 2:**
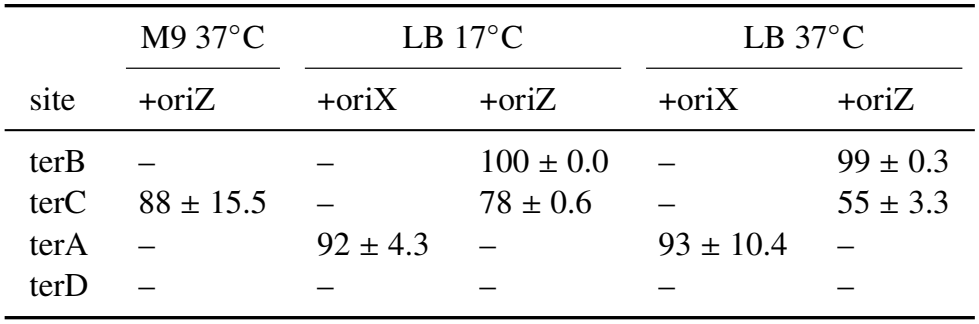
Blocking probabilities at ter sites. Estimated probability (in percentage) of a fork to be blocked at a non-permissive *ter* site. Empty entries represent cases in which VeloGP does not detect significant stalling.

|  | M9 37°C | LB 17°C |  | LB 37°C |  |
| site | +oriZ | +oriX | +oriZ | +oriX | +oriZ |
|---|---|---|---|---|---|
| terB | – | – | 100 ± 0.0 | – | 99 ± 0.3 |
| terC | 88 ± 15.5 | – | 78 ± 0.6 | – | 55 ± 3.3 |
| terA | – | 92 ± 4.3 | – | 93 ± 10.4 | – |
| terD | – | – | – | – | – |

### 3.7 Gene expression scales linearly with dosage for a majority of genes

Early replication of regions surrounding an origin, including ectopic ones, increases the gene dosage in those regions. To test the consequences of this effect for the transcriptome, we performed RNA-seq on aliquots of the MFA-seq LB 37°C samples of *+oriX* and *+oriZ*. We found that changes in expression match changes in dosage for most of the differentially expressed (DE) genes between mutants and wild type, (Fig. 5a). More specifically, out of a total of 4278 protein coding genes, we identified 1378 differentially expressed (DE) genes (32%) in the *+oriX* mutant and 1611 DE genes (38%) in the *+oriZ* mutant, and on average the expression level of these genes changes proportionally to the change in dosage for both mutants (Fig. 5b).

**Figure 5:**
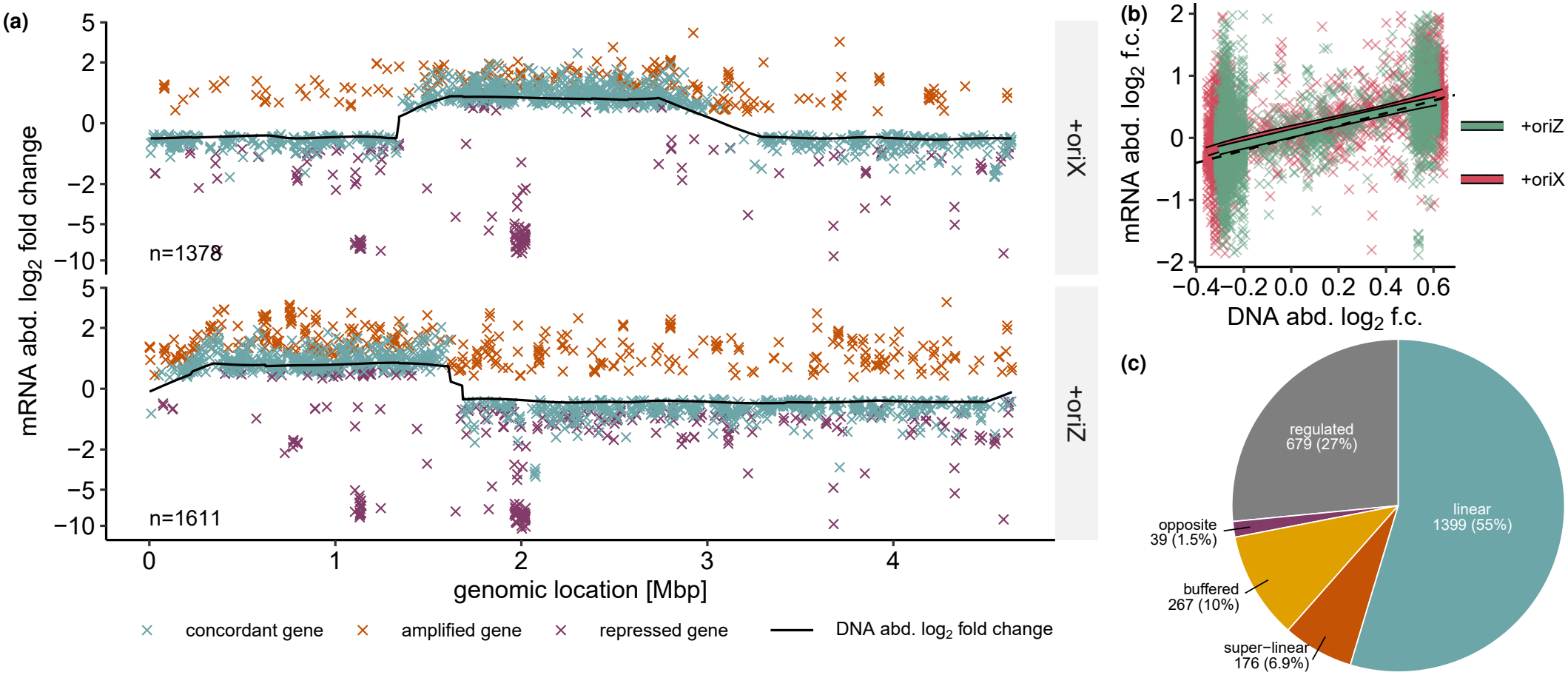
Dosage-dependent gene expression. **(a).** Differentially expressed (DE) genes between WT and *+oriX* (*n* = 1378 DE genes) and *+oriZ* (*n* = 1611 DE genes). Concordant DE genes (1017 for *+oriX*, 989 for *+oriZ*) present an expression change matching the change in gene dosage (Fig. S12), amplified genes (210 for *+oriX*, 354 for *+oriZ*) present a stronger expression than predicted by gene dosage, while repressed genes (151 for *+oriX*, 268 for *+oriZ*) show a weaker expression. The two clusters at ≈1.1 Mb and ≈2 Mb are flagellum- and chemotaxis-related (Tab. S5). **(b)**. Change in the expression of DE genes vs. change in gene dosage for *+oriX* (red) and *+oriZ* (green). Crosses show individual genes, thick lines show LOESS-smoothed dosage response for each mutant, and dashed line indicates a linear relationship between gene dosage and expression. **(c)** Classification of genes according to their dosage response across both mutants.

However, 210 (15%) of DE genes for *+oriX* and 354 (22%) for *+oriZ* are amplified compared to their expected change from dosage, while 151 DE genes (11%) for *+oriX* and 268 (17%) for *+oriZ* are relatively repressed. The set of repressed genes contains, in both mutants, two clusters of chemotaxis and motility-related genes located at about ≈1.1Mb and 2Mb (Table S5). Correspondingly, chemotaxis and motility-related GO terms and pathways show up as enriched among the repressed genes in both mutants (Tables S6, S7). However, it is unclear whether repression of chemotaxis is an indirect effect of gene dosage changes, or an artifact of the mutant’s genetic background. Moreover, in the *+oriX* mutant, the ectopic origin is inserted into a gene involved in phenylalanine biosynthesis (*pheA*) which is thus knocked out; this may also explain some of the observed gene expression changes. Among amplified genes, *+oriZ* shows 14 pathways as enriched, in particular those pertaining to amino-acid synthesis and carbon metabolism. In *+oriX*, the only enriched pathways among the amplified genes are histidine and thiamine metabolism.

Comparing each individual mutant with the wild type, only genes close to the ectopic origin undergo a significant change in dosage. Combining the data from both mutants permits us to classify 2560 of all 4464 annotated genes according to their dosage response. Expression levels of 27% of the classifiable genes appear unrelated to dosage; these genes are classified as regulated. 55% are found to be linear, 6.9% to be super-linear, 10% to be buffered (i.e. sub-linear) and 1.5% respond opposite to the change in dosage (Fig. 5c).

## 4 Discussion

We introduced the VeloGP algorithm to infer detailed spatio-temporal variations in replication velocity from MFA-seq data. Compared to approaches like lag-time analysis (Huang et al., 2023), VeloGP is based on a stringent model of the connection between the location- and time-dependent fork velocities and per-window read counts observed in MFA-seq experiments. VeloGP is versatile enough to be applied to a broad range of prokaryotes, including organisms with multiple chromosomes or multiple origins per chromosome.

Fork velocity profiles produced by VeloGP offer enough resolution to study the competition between replication forks in ectopic origin mutants of *E. coli* K12 MG1655 (Fig. 2c). Our analysis reveals a complex pattern of velocity variations that are negatively correlated with fork concentration (Fig. 2c and Fig. 3c). This result supports the hypothesis that competition among concurrently operating forks is the main cause of variations in their velocity (Bhat et al., 2022; Huang et al., 2023; Pflug et al., 2024; Skovgaard, 2025).

The observed velocity variations are quantitatively explained by a model in which fork velocity is affected by dNTP concentration, which in turn is determined by supply via RNR (ribonucleotide reductase) and demand from the forks themselves. This link between dNTP pool size and fork velocity agrees with two previous observations. Firstly, fork velocity and mutation rate seem to be correlated (Bhat et al., 2022). Secondly, a larger dNTP pool increases the nucleotide insertion rate at the cost of a higher error rate (Kunkel, 2004; Kunkel et al., 1981; Schaaper and Mathews, 2013). Our model accounts for allosteric regulation of RNR activity via competitive binding of rNTs and dNTs which helps to regulate the dNTP pool size. Our model predicts, however, that this regulation is only effective during active replication; in the absence of forks, the predicted dNTP pool size keeps increasing despite the diminished activity of RNR as the dNTP pool size grows (SI S2 *RNR and replication kinetics*). This may explain why *E. coli* tightly controls RNR expression and turnover through multiple feedback loops which act in response to dNTP levels (Rozman Grinberg et al., 2022) and replication initiation (Dillon et al., 2018; Gon et al., 2006; Sun and Fuchs, 1992), effects that for simplicity we did not include in the model.

In ectopic origin mutants, these additional feedback mechanisms could lead to additional RNR expression as a response to the drop in dNTP level after initiation of an ectopic origin. After completion of a short replichore, this additional RNR might be responsible for the observed increase of fork velocities beyond the maximum in the wild type. More broadly, a detailed dynamic model of RNR regulation may explain the residual variations in velocity that are not explained by our model, a challenge that we leave for a future study.

The predictions of VeloGP on sequence-dependent stalling provides a method to quantify such phenomena from MFA-seq data. VeloGP infers that forks stall when replicating a highly transcribed *rRNA* genes for about 2% of the *C* period or less. The observed slowdown is about 5× – 7× larger when rRNA genes are transcribed opposite to their replication direction, in agreement with literature (Dimude et al., 2018; Ivanova et al., 2015; Syeda et al., 2020). As previously described (Dimude et al., 2018; Ivanova et al., 2015), the locations of the ectopic origins in *+oriX* and *+oriZ* mutants causes forks originating from an ectopic origin to reach the terminus early. These forks are thus blocked at one of the non-permissive *ter* sites (replication fork traps) past the terminus. Converting the slowdown estimated at these sites into a blocking probability predicts that strong *ter* sequences, particularly *terB*, are able to block the vast majority of forks, while previous studies estimate a blocking probability of about 50% in vivo (Duggin and Bell, 2009; Elshenawy et al., 2015). This discrepancy persists when blocking probabilities are instead estimated by VeloMix, which explicitly models stochastic blocking events. This discrepancy may be due to the replichore geometry: at least 50% of forks are stopped at *terC* before reaching *terB* which limits the resolution with which blocking events at *terB* can be resolved.

Similarly, firing delays at ectopic origins can instead be interpreted as occasional firing failures, with estimated failure rates of 6% – 14% in fast growth conditions. For single-origin bacteria in the overlapping replication cycle regime, such failures are not necessarily fatal. These failures could simply cause a delay in the cell cycle of the next generation, whenever offspring do not inherit a partially replicated genome. In contrast, for multi-origin bacteria, a failure inverts the replication direction in the vicinity of the failed origin. This opens the possibility for head-on collisions between forks and RNA polymerases with potentially worse consequences such as DNA damage (Srivatsan et al., 2010). This risk may be a reason why a single origin of replication is advantageous for bacteria.

Our study shows that VeloGP (and VeloMix) can be applied to quantitatively study complex genomic events using MFA-seq data. A more detailed study of these processes, possibly employing a wider variety of mutants with altered replication programs, represents an interesting extension for future studies.

In addition to affecting the replication program, ectopic origins cause major transcriptomic changes. Changes in gene dosage often cause a corresponding change in gene expression (Chandler and Pritchard, 1975; Sousa et al., 1997) consistent with theory (Lin and Amir, 2018). Bacteria exploit this dependence by placing highly transcribed genes close to the origin of replication (Couturier and Rocha, 2006). In line with these results, we find an increase in expression proportional to dosage for about 55% of classifiable genes in ectopic mutants. This number is about 1.4-fold larger than the estimate from a recent single-cell study (39%) (Pountain et al., 2024). The difference is likely explained by a difference in methodology: The single-cell study by Pountain et al. (2024) may have detected deviations from the proportionality relation which average out in our population-wide data.

While a majority of genes respond linearly to changes in gene dosage, we found other classes of dosage response, each composed of a large number of genes. In particular, regulatory mechanisms seem to fully counteract the change due to dosage for about a quarter of genes. This result is in line with a recent estimate that 78% of genes show at least some dosage-dependence (Teufel et al., 2023). Since a minority of genes is regulated strongly enough to counteract dosage changes, proteome allocation is likely heavily affected by the introduction of ectopic origins. Other perturbations of proteome allocation have shown to push cells out of their optimal operating regime, thereby negatively affecting the growth rate (Scott et al., 2010). This may explain why ectopic origin mutants show a reduced growth rate despite their shortened *C* periods.

More broadly, our results demonstrate that VeloGP provides detailed insight into replication programs. This makes it a valuable tool for studying the interactions between concurrent replication processes, as well as the interplay between replication and other cellular processes such as transcription. Thanks to its underlying biophysical model, VeloGP can identify regions in which replication behaves unexpectedly. It can therefore become a precious tool to detect data issues such as mismatched reference genomes, but also to pinpoint genuinely new biological phenomena.

## Statements

## Acknowledgments

We thank A. Sassi for many helpful discussions about RNR and its interaction with replication. We are grateful for the help and support provided by the Scientific Computing and Data Analysis (SCDA) section of the Research Support Division at OIST and the DNA Sequencing Section of OIST (SQC), in particular N. Arasaki. This work was supported by JSPS KAKENHI Grants No. 25K18435 (PI Florian Pflug) and 23K25843 (PI Simone Pigolotti).

## Data availability

All sequencing data produced for this study has been deposited into DDBJ (DNA Databank of Japan), BioProject accession PRJDB46240 runs DRR1293222 through DRR1293297.

## Code availability

VeloGP is available under an open source license at https://github.com/oist/VeloGP, and has been integrated into our open source MFA-seq pipeline (https://github.com/oist/MFASeqPipeline). All R scripts used to perform the analysis and create the figures presented in this study are available at https://github.com/oist/QuantifyingEctopicOriginReplicationDynamicsPaper.

## Generative AI statement

The initial implementations of VeloGP and MFASeqPipeline, and all initial analysis of the results, were carried out without the use of generative AI. Generative AI was used to test, polish and document the software, implement some optional features such as VeloMix, and in part of the analysis of transcriptomic data.

## Supplementary Tables

**Table S1:** RNR and DNAP kinetic parameters. Parameters of the kinetic RNR and DNAP model (Fig. 3) at different temperatures, see SI S2 *RNR and Replication Kinetics* for details. About 2,500 RNR holoenzymes per cell at 37°C agrees well with Eriksson et al. (1977).

| °C | *v̄*<sub>0</sub> [bp/s] | *V*<sub>0</sub> [L] | rNT (*B*) [mM] | RNR (*S*) [copies/*V*<sub>0</sub>] | *κ* | RNR-ATP [%] | *v<sub>r</sub>* [NT/s] | *K<sub>p</sub>* [*µ*M] | *v<sub>p</sub>* [bp/s] |
|---|---|---|---|---|---|---|---|---|---|
| 17 | 199 | 1e-15 | 5 | 898 | 1e-03 | 10 – 32 | 7 | 10 | 398 |
| 22 | 350 | 1e-15 | 5 | 2020 | 1e-03 | 15 – 31 | 7 | 10 | 699 |
| 27 | 504 | 1e-15 | 5 | 2370 | 1e-03 | 17 – 35 | 7 | 10 | 1008 |
| 32 | 831 | 1e-15 | 5 | 2502 | 1e-03 | 24 – 44 | 7 | 10 | 1663 |
| 37 | 927 | 1e-15 | 5 | 2547 | 1e-03 | 25 – 57 | 7 | 10 | 1855 |

**Table S2:**
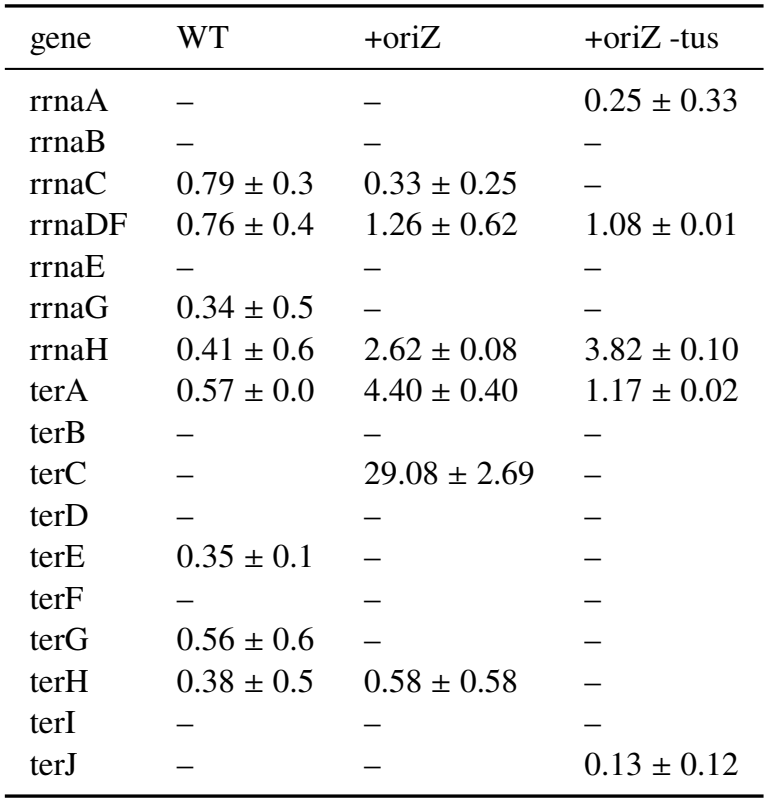
Replication stalls at rRNA genes and ter sites in M9+Tris medium. Delays in percent of the *C* period at rRNA genes A-H and *ter* sites A-J in wild type and ectopic origin mutants. Only non-zero delays across all replicates are shown.

**Table S3:**
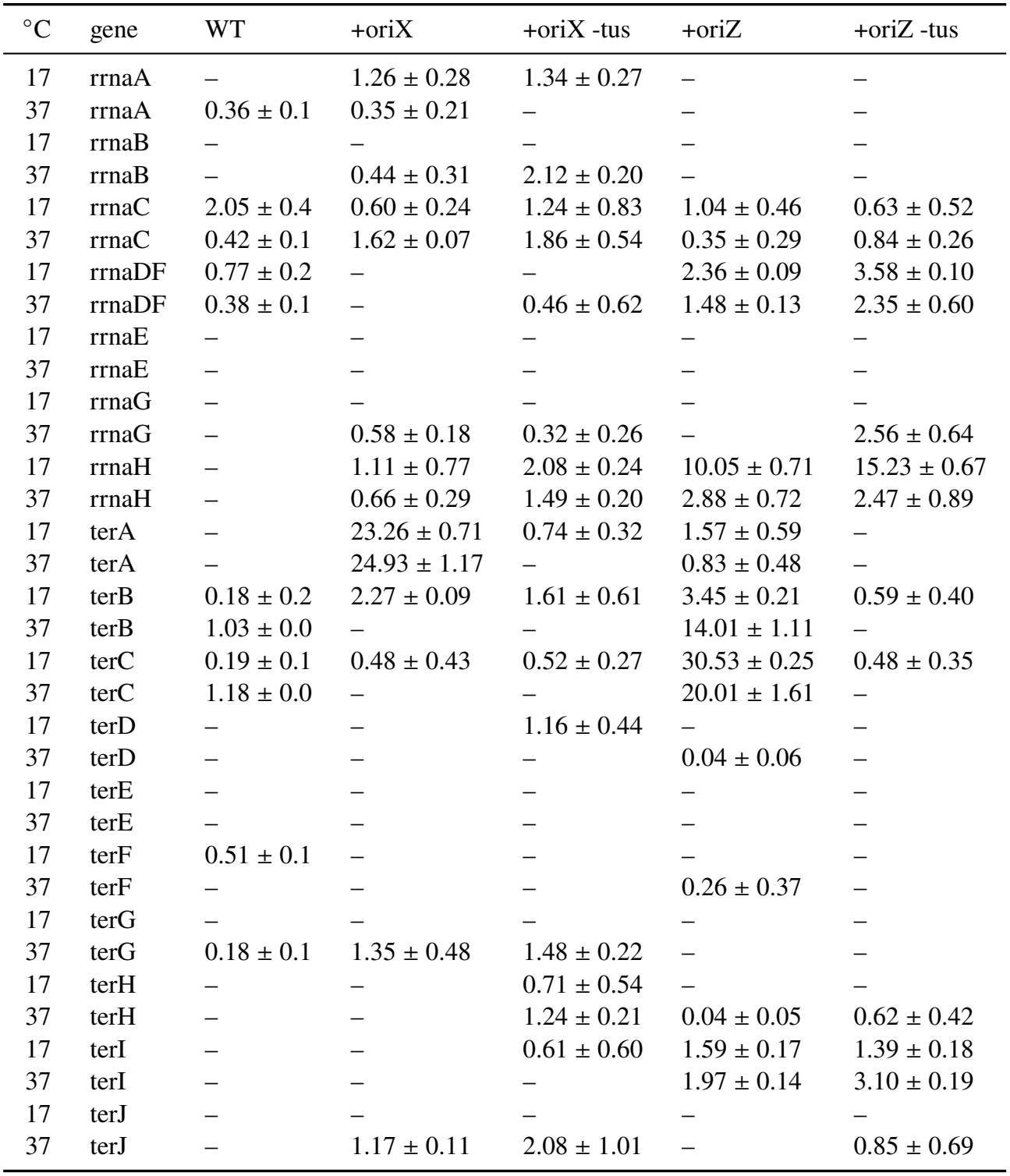
Replication stalls at rRNA genes and *ter* sites in LB medium. Delays in percent of the *C* period at rRNA genes A-H and *ter* sites A-J in wild type and ectopic origin mutants. Only non-zero delays across all replicates are shown.

| °C | gene | WT | +oriX | +oriX -tus | +oriZ | +oriZ -tus |
|---|---|---|---|---|---|---|
| 17 | rrnaA | – | 1.26 ± 0.28 | 1.34 ± 0.27 | – | – |
| 37 | rrnaA | 0.36 ± 0.1 | 0.35 ± 0.21 | – | – | – |
| 17 | rrnaB | – | – | – | – | – |
| 37 | rrnaB | – | 0.44 ± 0.31 | 2.12 ± 0.20 | – | – |
| 17 | rrnaC | 2.05 ± 0.4 | 0.60 ± 0.24 | 1.24 ± 0.83 | 1.04 ± 0.46 | 0.63 ± 0.52 |
| 37 | rrnaC | 0.42 ± 0.1 | 1.62 ± 0.07 | 1.86 ± 0.54 | 0.35 ± 0.29 | 0.84 ± 0.26 |
| 17 | rrnaDF | 0.77 ± 0.2 | – | – | 2.36 ± 0.09 | 3.58 ± 0.10 |
| 37 | rrnaDF | 0.38 ± 0.1 | – | 0.46 ± 0.62 | 1.48 ± 0.13 | 2.35 ± 0.60 |
| 17 | rrnaE | – | – | – | – | – |
| 37 | rrnaE | – | – | – | – | – |
| 17 | rrnaG | – | – | – | – | – |
| 37 | rrnaG | – | 0.58 ± 0.18 | 0.32 ± 0.26 | – | 2.56 ± 0.64 |
| 17 | rrnaH | – | 1.11 ± 0.77 | 2.08 ± 0.24 | 10.05 ± 0.71 | 15.23 ± 0.67 |
| 37 | rrnaH | – | 0.66 ± 0.29 | 1.49 ± 0.20 | 2.88 ± 0.72 | 2.47 ± 0.89 |
| 17 | terA | – | 23.26 ± 0.71 | 0.74 ± 0.32 | 1.57 ± 0.59 | – |
| 37 | terA | – | 24.93 ± 1.17 | – | 0.83 ± 0.48 | – |
| 17 | terB | 0.18 ± 0.2 | 2.27 ± 0.09 | 1.61 ± 0.61 | 3.45 ± 0.21 | 0.59 ± 0.40 |
| 37 | terB | 1.03 ± 0.0 | – | – | 14.01 ± 1.11 | – |
| 17 | terC | 0.19 ± 0.1 | 0.48 ± 0.43 | 0.52 ± 0.27 | 30.53 ± 0.25 | 0.48 ± 0.35 |
| 37 | terC | 1.18 ± 0.0 | – | – | 20.01 ± 1.61 | – |
| 17 | terD | – | – | 1.16 ± 0.44 | – | – |
| 37 | terD | – | – | – | 0.04 ± 0.06 | – |
| 17 | terE | – | – | – | – | – |
| 37 | terE | – | – | – | – | – |
| 17 | terF | 0.51 ± 0.1 | – | – | – | – |
| 37 | terF | – | – | – | 0.26 ± 0.37 | – |
| 17 | terG | – | – | – | – | – |
| 37 | terG | 0.18 ± 0.1 | 1.35 ± 0.48 | 1.48 ± 0.22 | – | – |
| 17 | terH | – | – | 0.71 ± 0.54 | – | – |
| 37 | terH | – | – | 1.24 ± 0.21 | 0.04 ± 0.05 | 0.62 ± 0.42 |
| 17 | terI | – | – | 0.61 ± 0.60 | 1.59 ± 0.17 | 1.39 ± 0.18 |
| 37 | terI | – | – | – | 1.97 ± 0.14 | 3.10 ± 0.19 |
| 17 | terJ | – | – | – | – | – |
| 37 | terJ | – | 1.17 ± 0.11 | 2.08 ± 1.01 | – | 0.85 ± 0.69 |

**Table S4:** Replication stalls at rRNA genes and *ter* sites in continuous culture in M9+MOPS and P-restricted M9+MOPS medium (1/20 P compared to M9+MOPS). Delays in percent of the *C* period at rRNA genes A-H and *ter* sites A-J in wild type and *+oriZ* origin mutants. Only non-zero delays across all replicates are shown. Replicate 2 of *+oriZ* for P-restricted M9+MOPS was omitted; for that replicate the *C* period was unrealistically short, likely because the growth rate was not stabilized sufficiently when the sample was taken.

|  | M9 |  |  | M9 -P |  |  |
| gene | WT | +oriZ | +oriZ -tus | WT -P | +oriZ -P | +oriZ -tus -P |
|---|---|---|---|---|---|---|
| rrnaA | – | 1.26 ± 0.40 | 2.35 ± 0.46 | 2.70 ± 0.5 | 4.21 ± NA | 1.58 ± 0.44 |
| rrnaB | – | 0.70 ± 0.42 | – | – | – | – |
| rrnaC | 1.21 ± 0.4 | 2.50 ± 0.52 | 2.24 ± 0.44 | – | – | – |
| rrnaDF | 1.07 ± 0.3 | 1.77 ± 0.69 | 1.12 ± 0.05 | 2.01 ± 0.3 | 1.99 ± NA | – |
| rrnaE | – | 0.49 ± 0.20 | 1.92 ± 0.62 | 0.65 ± 0.2 | 3.45 ± NA | 7.54 ± 0.72 |
| rrnaG | – | – | – | 0.28 ± 0.2 | – | – |
| rrnaH | 0.92 ± 0.2 | 3.95 ± 0.13 | 7.51 ± 0.30 | 0.64 ± 0.5 | – | 9.33 ± 3.36 |
| terA | – | 4.43 ± 0.08 | 1.81 ± 0.80 | – | 7.69 ± NA | 1.12 ± 1.54 |
| terB | 1.12 ± 0.2 | 3.58 ± 0.31 | – | 0.90 ± 0.7 | – | – |
| terC | – | 23.85 ± 1.37 | 0.63 ± 0.57 | – | 15.68 ± NA | – |
| terD | 0.47 ± 0.7 | – | 1.44 ± 0.66 | – | 0.91 ± NA | – |
| terE | 1.72 ± 0.6 | – | 0.08 ± 0.02 | 0.76 ± 0.6 | 2.36 ± NA | – |
| terF | 0.80 ± 0.5 | – | – | – | – | – |
| terG | 2.46 ± 0.2 | – | 2.42 ± 0.16 | – | – | – |
| terH | 0.53 ± 0.4 | – | – | – | 2.58 ± NA | – |
| terI | – | – | – | – | 4.96 ± NA | – |
| terJ | – | – | 1.05 ± 0.47 | – | – | – |

**Table S5:** Chemotaxis-related clusters. Strongly down-regulated clusters at positions ≈ 1.1 Mb and ≈ 2 Mb in Fig. 5.

| gene | pos | logFC | logCPM |
|---|---|---|---|
| csgC | 1105127 | +oriX=-7.5 +oriZ=-7.7 | +oriX=2.7 +oriZ=2.7 |
| ymdA | 1105570 | +oriX=-7.2 +oriZ=-5.1 | +oriX=3.7 +oriZ=3.7 |
| flgN | 1129622 | +oriX=-7.2 +oriZ=-6 | +oriX=5.3 +oriZ=5.3 |
| flgM | 1129982 | +oriX=-6.8 +oriZ=-5.6 | +oriX=5.4 +oriZ=5.4 |
| flgA | 1130534 | +oriX=-6.8 +oriZ=-6.5 | +oriX=7.1 +oriZ=7.1 |
| flgB | 1131226 | +oriX=-7.9 +oriZ=-8.6 | +oriX=7.7 +oriZ=7.7 |
| flgC | 1131640 | +oriX=-8.1 +oriZ=-8.3 | +oriX=8 +oriZ=8 |
| flgD | 1132202 | +oriX=-7.7 +oriZ=-7.8 | +oriX=8 +oriZ=8 |
| flgE | 1133178 | +oriX=-7.7 +oriZ=-8.1 | +oriX=8.3 +oriZ=8.3 |
| flgF | 1134180 | +oriX=-7.1 +oriZ=-7.9 | +oriX=7.3 +oriZ=7.3 |
| flgG | 1135120 | +oriX=-7.1 +oriZ=-7.3 | +oriX=7.4 +oriZ=7.4 |
| flgH | 1135913 | +oriX=-7.2 +oriZ=-7 | +oriX=6.3 +oriZ=6.3 |
| flgI | 1136822 | +oriX=-7.1 +oriZ=-6.8 | +oriX=6.3 +oriZ=6.3 |
| flgJ | 1137842 | +oriX=-7 +oriZ=-6.2 | +oriX=5.9 +oriZ=5.9 |
| flgK | 1139200 | +oriX=-8 +oriZ=-7.9 | +oriX=7.6 +oriZ=7.6 |
| flgL | 1140510 | +oriX=-7.4 +oriZ=-6.9 | +oriX=7.3 +oriZ=7.3 |
| flhE | 1962776 | +oriX=-5.3 +oriZ=-8.1 | +oriX=4.7 +oriZ=4.7 |
| flhA | 1964011 | +oriZ=-6.6 | +oriZ=6.7 |
| flhB | 1965617 | +oriX=-6.1 +oriZ=-7.8 | +oriX=5.5 +oriZ=5.5 |
| cheZ | 1966715 | +oriX=-6.4 +oriZ=-7.1 | +oriX=7 +oriZ=7 |
| cheY | 1967242 | +oriX=-6.4 +oriZ=-7.7 | +oriX=6.6 +oriZ=6.6 |
| cheB | 1967976 | +oriX=-6.4 +oriZ=-7.3 | +oriX=6.4 +oriZ=6.4 |
| cheR | 1968934 | +oriX=-7.5 +oriZ=-8.3 | +oriX=5.5 +oriZ=5.5 |
| tap | 1970184 | +oriX=-7.8 +oriZ=-9.2 | +oriX=7 +oriZ=7 |
| tar | 1971860 | +oriX=-8.6 +oriZ=-9.4 | +oriX=7.4 +oriZ=7.4 |
| cheW | 1973088 | +oriX=-6.9 +oriZ=-8.1 | +oriX=6.6 +oriZ=6.6 |
| cheA | 1974342 | +oriX=-7.7 +oriZ=-8.2 | +oriX=8 +oriZ=8 |
| motB | 1975792 | +oriX=-7.7 +oriZ=-7.8 | +oriX=6.7 +oriZ=6.7 |
| motA | 1976696 | +oriX=-8.5 +oriZ=-9.5 | +oriX=7 +oriZ=7 |
| yecR | 1988384 | +oriX=-5.3 +oriZ=-6.7 | +oriX=4.7 +oriZ=4.7 |
| fliZ | 2000748 | +oriX=-6.6 +oriZ=-7.8 | +oriX=5.8 +oriZ=5.8 |
| fliA | 2001430 | +oriX=-7.3 +oriZ=-10 | +oriX=6.8 +oriZ=6.8 |
| fliC | 2002858 | +oriX=-8.8 +oriZ=-10 | +oriX=11 +oriZ=11 |
| fliD | 2004575 | +oriX=-7.5 +oriZ=-8.7 | +oriX=6.4 +oriZ=6.4 |
| fliS | 2005508 | +oriX=-8.1 +oriZ=-7.9 | +oriX=5.4 +oriZ=5.4 |
| fliT | 2005896 | +oriX=-6.8 +oriZ=-8.3 | +oriX=5.7 +oriZ=5.7 |
| fliE | 2012857 | +oriX=-6.6 +oriZ=-7.8 | +oriX=5.2 +oriZ=5.2 |
| fliF | 2014058 | +oriX=-7.1 +oriZ=-8.5 | +oriX=7.3 +oriZ=7.3 |
| fliG | 2015378 | +oriX=-6.4 +oriZ=-8.2 | +oriX=7.1 +oriZ=7.1 |
| fliH | 2016211 | +oriX=-6.1 +oriZ=-8.2 | +oriX=6.5 +oriZ=6.5 |
| fliI | 2017240 | +oriX=-6.9 +oriZ=-7.8 | +oriX=6.5 +oriZ=6.5 |
| fliJ | 2018168 | +oriX=-5.4 +oriZ=-9.1 | +oriX=4.8 +oriZ=4.8 |
| fliK | 2018950 | +oriX=-6.1 +oriZ=-8.6 | +oriX=4.4 +oriZ=4.4 |
| fliL | 2019850 | +oriX=-6.2 +oriZ=-9 | +oriX=6.1 +oriZ=6.1 |
| fliM | 2020589 | +oriX=-6.3 +oriZ=-8.1 | +oriX=7.3 +oriZ=7.3 |
| fliN | 2021294 | +oriX=-7.4 +oriZ=-8.5 | +oriX=6.6 +oriZ=6.6 |
| fliO | 2021686 | +oriX=-6.9 +oriZ=-8.8 | +oriX=6.3 +oriZ=6.3 |
| fliP | 2022238 | +oriX=-6.6 +oriZ=-8.5 | +oriX=5.8 +oriZ=5.8 |
| fliQ | 2022750 | +oriX=-5.6 +oriZ=-7.2 | +oriX=4.7 +oriZ=4.7 |
| fliR | 2023286 | +oriX=-5.5 +oriZ=-10 | +oriX=3.3 +oriZ=3.3 |

**Table S6:** Enriched pathways among discordant DE genes. Only pathways with a p-value ≤ 10^−6^ are shown.

| Pathway | oriX amplified | oriX repressed | oriZ amplified | oriZ repressed |
|---|---|---|---|---|
| 2-Oxocarboxylic acid metabolism | - | - | 18/31 p=3.4e-11 | - |
| ABC transporters | - | - | 41/161 p=4.3e-09 | - |
| Bacterial chemotaxis | - | 17/20 p=1.8e-21 | - | 16/20 p=2.4e-15 |
| Biosynthesis of amino acids | - | - | 52/115 p=1.2e-23 | - |
| Biosynthesis of secondary metabolites | - | - | 95/343 p=1.4e-23 | - |
| Biosynthesis of siderophore group nonribosomal peptides | - | - | 7/8 p=6.5e-07 | - |
| C5-Branched dibasic acid metabolism | - | - | 9/10 p=7.6e-09 | - |
| Carbon metabolism | - | - | 35/104 p=1.5e-11 | - |
| Citrate cycle (TCA cycle) | - | - | 16/28 p=6.2e-10 | - |
| Flagellar assembly | - | 42/44 p=3.9e-58 | - | 43/44 p=6.3e-49 |
| Glycine, serine and threonine metabolism | - | - | 19/37 p=1.7e-10 | - |
| Glyoxylate and dicarboxylate metabolism | - | - | 15/36 p=5.2e-07 | - |
| Histidine metabolism | - | - | 8/9 p=7.1e-08 | - |
| Metabolic pathways | - | - | 143/837 p=4e-14 | - |
| Microbial metabolism in diverse environments | - | - | 51/250 p=1.6e-07 | - |
| Thiamine metabolism | 8/15 p=5.6e-07 | - | - | - |
| Valine, leucine and isoleucine biosynthesis | - | - | 11/15 p=7.4e-09 | - |

**Table S7:** Enriched gene ontology (GO) terms among discordant DE genes. Only GO terms with a p-value ≤ 10^−6^ are shown.

| Ont | Term | oriX amplified | oriX repressed | oriZ amplified | oriZ repressed |
|---|---|---|---|---|---|
| BP | ’de novo’ UMP biosynthetic process | - | 6/7 p=8.5e-08 | - | - |
| BP | ’de novo’ pyrimidine nucleobase biosynthetic process | - | 6/8 p=3.3e-07 | - | - |
| BP | L-amino acid biosynthetic process | - | - | 45/102 p=1.1e-18 | - |
| BP | L-histidine biosynthetic process | - | - | 8/9 p=1.4e-07 | - |
| BP | SOS response | 11/29 p=1.3e-07 | - | - | - |
| BP | bacterial-type flagellum assembly | - | 18/28 p=8.1e-18 | - | 18/28 p=7.1e-14 |
| BP | bacterial-type flagellum organization | - | 24/34 p=4.7e-25 | - | 24/34 p=1.2e-19 |
| BP | bacterial-type flagellum-dependent cell motility | - | 41/73 p=7.2e-37 | - | 41/73 p=2.6e-27 |
| BP | bacterial-type flagellum-dependent swarming motility | - | 9/21 p=2.3e-07 | - | - |
| BP | chemotaxis | - | 32/37 p=1.2e-38 | - | 31/37 p=2.8e-29 |
| BP | enterobactin biosynthetic process | - | - | 8/8 p=1.7e-08 | - |
| BP | isoleucine biosynthetic process | - | - | 9/12 p=2.9e-07 | - |
| BP | protein secretion by the type III secretion system | - | 9/9 p=1.3e-12 | - | 9/9 p=1.3e-10 |
| BP | proteinogenic amino acid biosynthetic process | - | - | 46/103 p=2.3e-19 | - |
| BP | proton motive force-driven plasma membrane ATP synthesis | - | - | - | 7/8 p=1.5e-07 |
| BP | pyruvate family amino acid biosynthetic process | - | - | 14/19 p=1.5e-10 | - |
| BP | siderophore-iron import into cell | - | - | 14/22 p=3.1e-09 | - |
| BP | thiamine biosynthetic process | 8/14 p=1.5e-07 | - | - | - |
| BP | thiamine diphosphate biosynthetic process | 8/11 p=9.2e-09 | - | - | - |
| BP | tricarboxylic acid cycle | - | - | 20/27 p=1.1e-14 | - |
| CC | ATP-binding cassette (ABC) transporter complex | - | - | 39/126 p=1e-09 | - |
| CC | bacterial-type flagellum | - | 34/35 p=1.2e-45 | - | 34/35 p=1.5e-36 |
| CC | bacterial-type flagellum basal body, rod | - | 7/7 p=6e-10 | - | 7/7 p=3.1e-08 |
| CC | bacterial-type flagellum hook | - | 5/5 p=2.7e-07 | - | - |
| CC | bacterial-type flagellum motor | - | 7/8 p=4.6e-09 | - | 7/8 p=2.3e-07 |
| CC | bacterial-type flagellum secretion apparatus | - | 9/9 p=1.3e-12 | - | 9/9 p=2.1e-10 |
| CC | methyl accepting chemotaxis protein complex | - | 6/6 p=1.3e-08 | - | 6/6 p=3.7e-07 |
| CC | proton-transporting ATP synthase complex | - | - | - | 8/10 p=9.9e-08 |
| CC | type III protein secretion system complex | - | 9/9 p=1.3e-12 | - | 9/9 p=2.1e-10 |
| MF | cytoskeletal motor activity | - | 8/8 p=6.5e-12 | - | 8/8 p=7.9e-10 |
| MF | proton-transporting ATP synthase activity | - | - | - | 8/9 p=6.6e-09 |
| MF | siderophore uptake transmembrane transporter activity | - | - | 7/7 p=1.8e-07 | - |
| MF | transmembrane signaling receptor activity | - | 6/7 p=2.9e-08 | - | - |
| MF | vitamin binding | - | - | 26/77 p=4.9e-08 | - |

## Supplementary Figures

**Figure S1:**
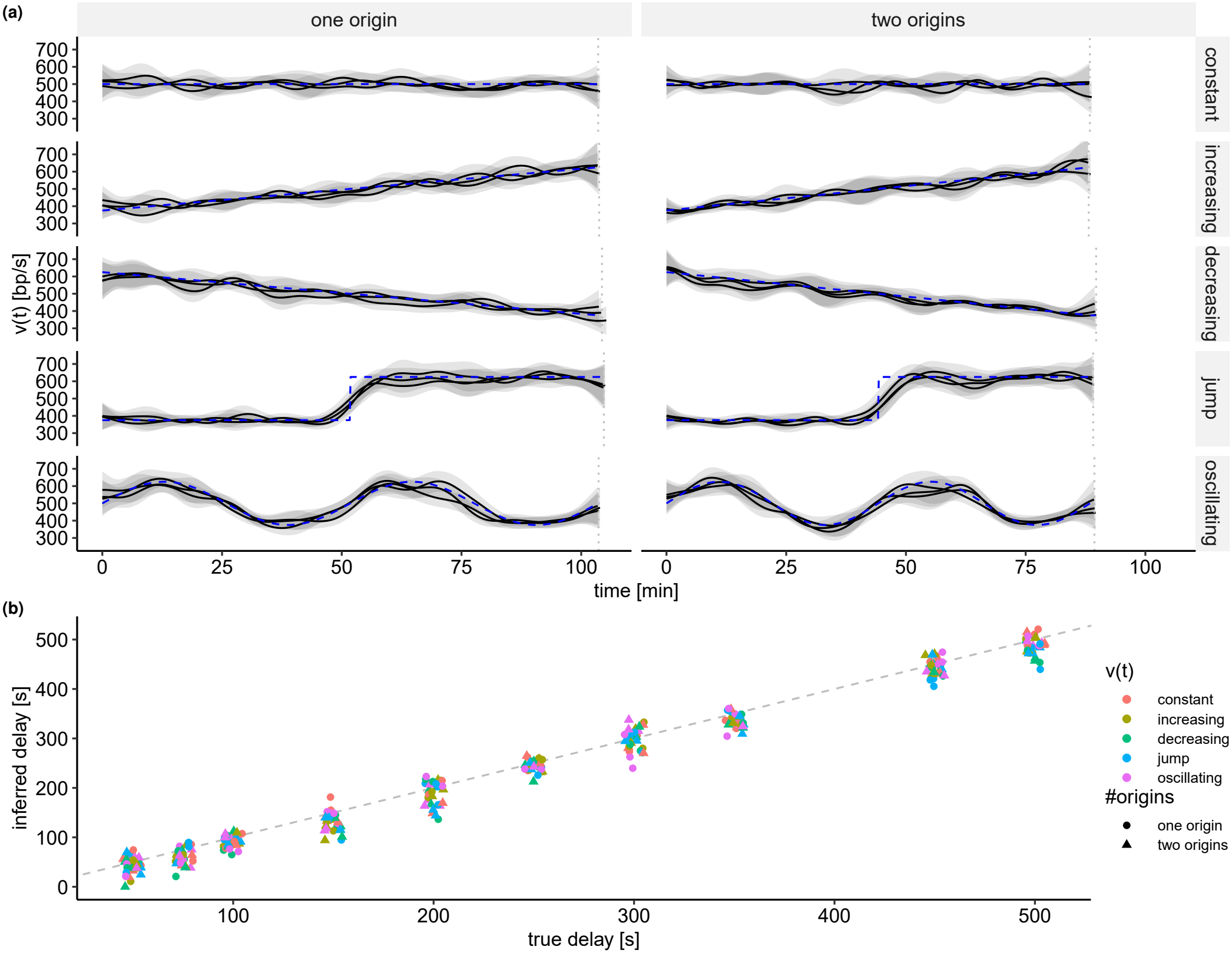
VeloGP accurately estimates *v(t)* and stall-related delays from simulated data. Fork trajectories were computed as described in the Methods for 10 stalling sites throughout a 5 Mb genome (50 s – 500 s), and all combination of (i) one or two origins and (ii) one of 5 qualitatively different types of velocity variations (constant, increasing, decreasing, jump, oscillation). For each case, true DNA abundances were then computed according to the expression *P* (*x*) = exp (−Λ*T* (*x*)) (see Methods), and read counts per 1 kb window were simulated using an overdispersion Poissonian model (additional variance 2· 10^−4^× mean) assuming approximately 10 million reads in total per library. Three replicates per case were simulated, and VeloGP was run with default settings to estimate *v* (*t*) and stalling delays. **(a)**. True (dashed blue) and estimated (solid black) *v* (*t*). **(b)**. True vs. estimated delays.

**Figure S2:**
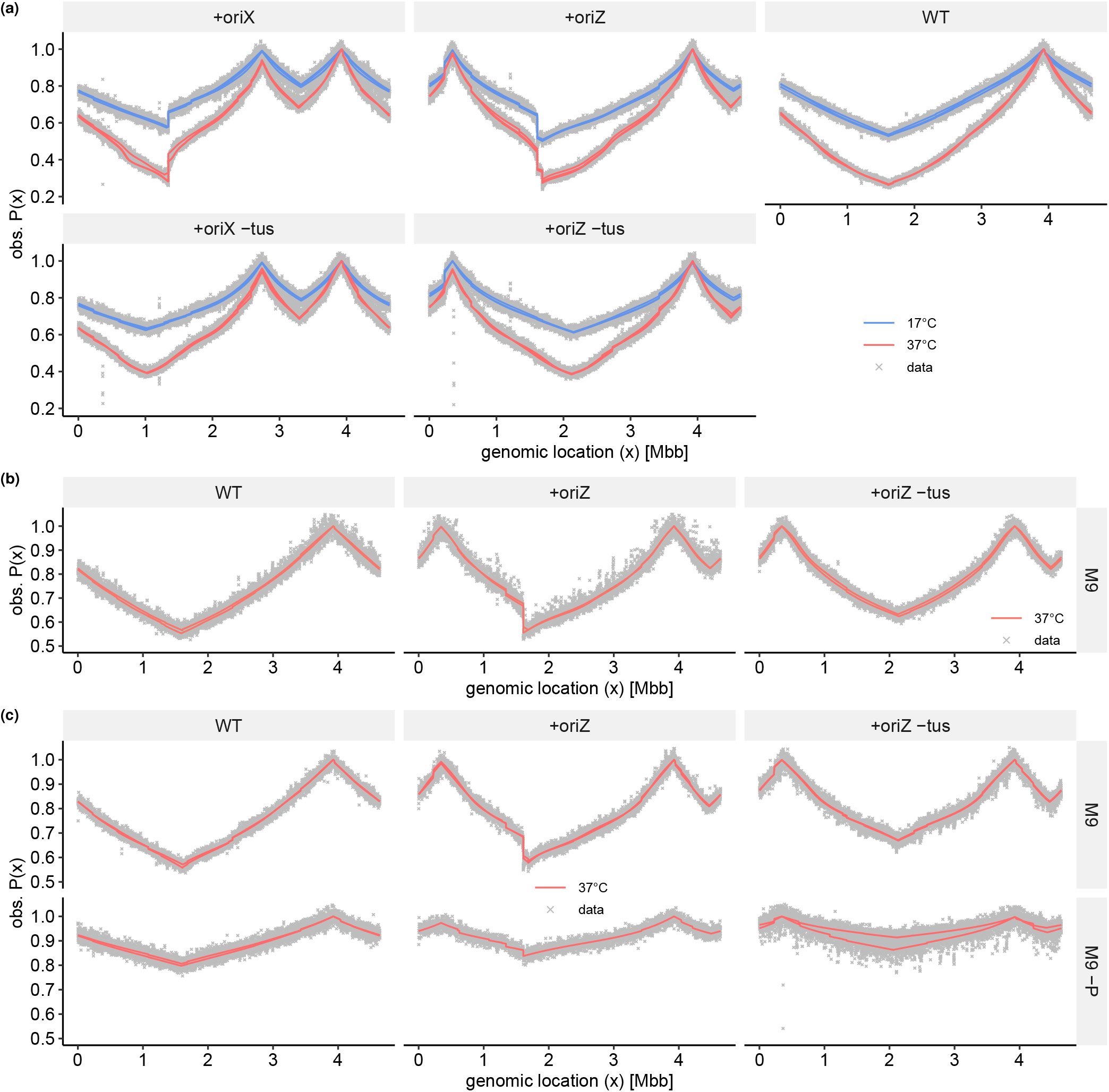
Observed DNA abundances and fitted VeloGP model. **(a).** Batch culture experiments using LB at 17°C and 37^°^ degrees. **(b)**. Batch culture experiments using M9+Tris at 37^°^ degrees. **(c)**. Continuous culture experiments using M9+MOPS and P-restricted M9+MOPS at 37^°^ degrees (1/20 *P* compared to M9+MOPS). Replicate 2 of *+oriZ* for P-restricted M9+MOPS was omitted; for that replicate the *C* period was unrealistically short, likely because the growth rate was not stabilized sufficiently when the sample was taken.

**Figure S3:**
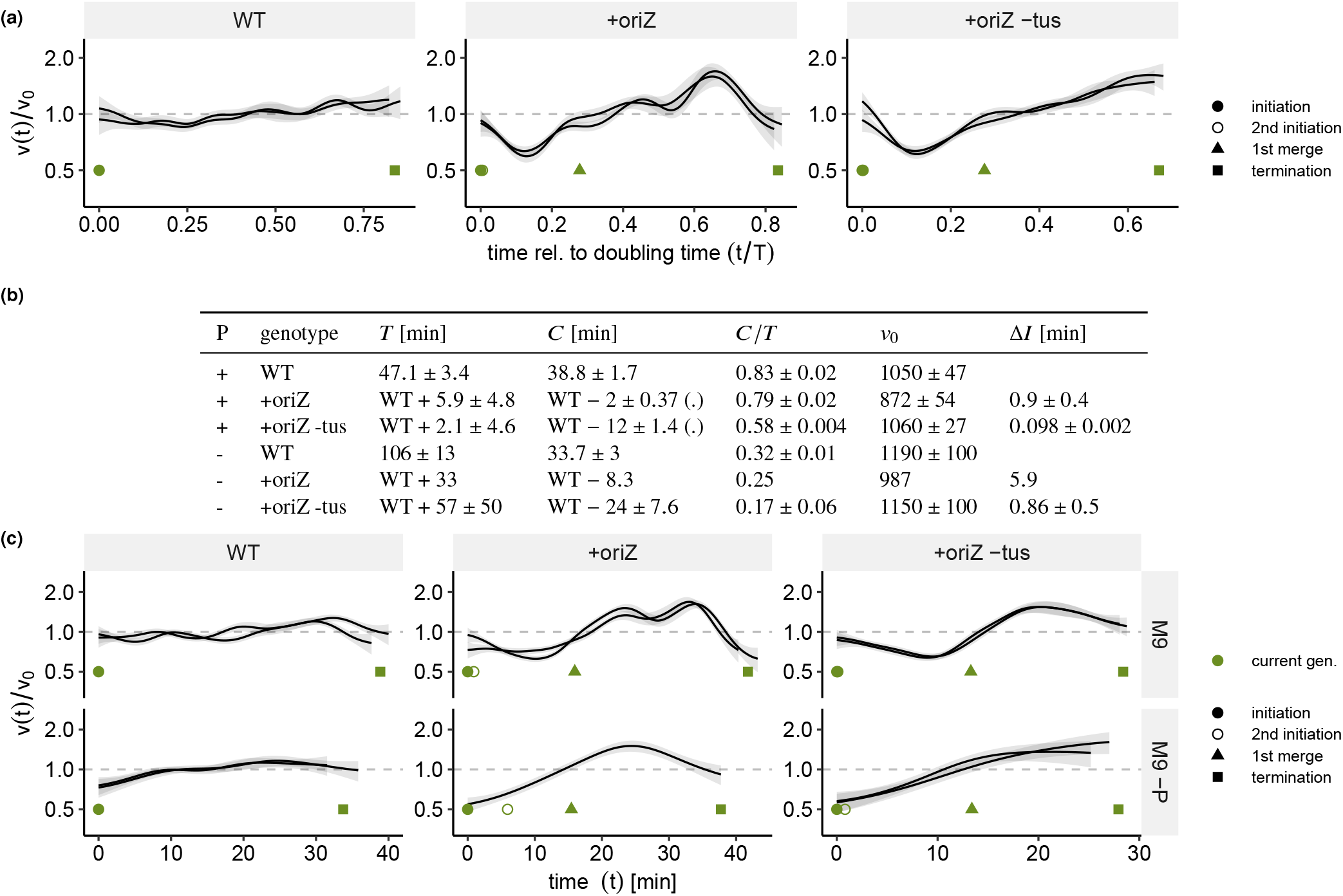
Estimated fork velocities of WT and *+oriZ* in M9. **(a).** Velocity variations estimated in M9+Tris at 37°C using batch culture experiments. **(b)** Replication timing in M9+MOPS and P-restricted M9+MOPS (1/20 *P* compared to M9+MOPS) in continuous culture experiments. Doubling time *T*, length of *C* period, baseline velocity *v*_0_, and delay Δ*I* between initiation at *oriC* and *oriZ*. Statistically significant deviations of *T* and *C* from the wild type are marked ‘***’ (*p* ≤0.001), ‘**’ (*p* ≤0.01), ‘*’ (*p*≤ 0.05), ‘.’ (*p* ≤0.1). P-values were computed using a paired t-test and account for the observed correlation of *C* and *T* by testing *C*/ *T*. **(c)**. Velocity variations estimated in M9+MOPS and P-restricted M9+MOPS at 37°C using a continuous cultures system. Replicate 2 of *+oriZ* for P-restricted M9+MOPS was omitted; for that replicate the *C* period was unrealistically short, likely because the growth rate was not stabilized sufficiently when the sample was taken.

**Figure S4:**
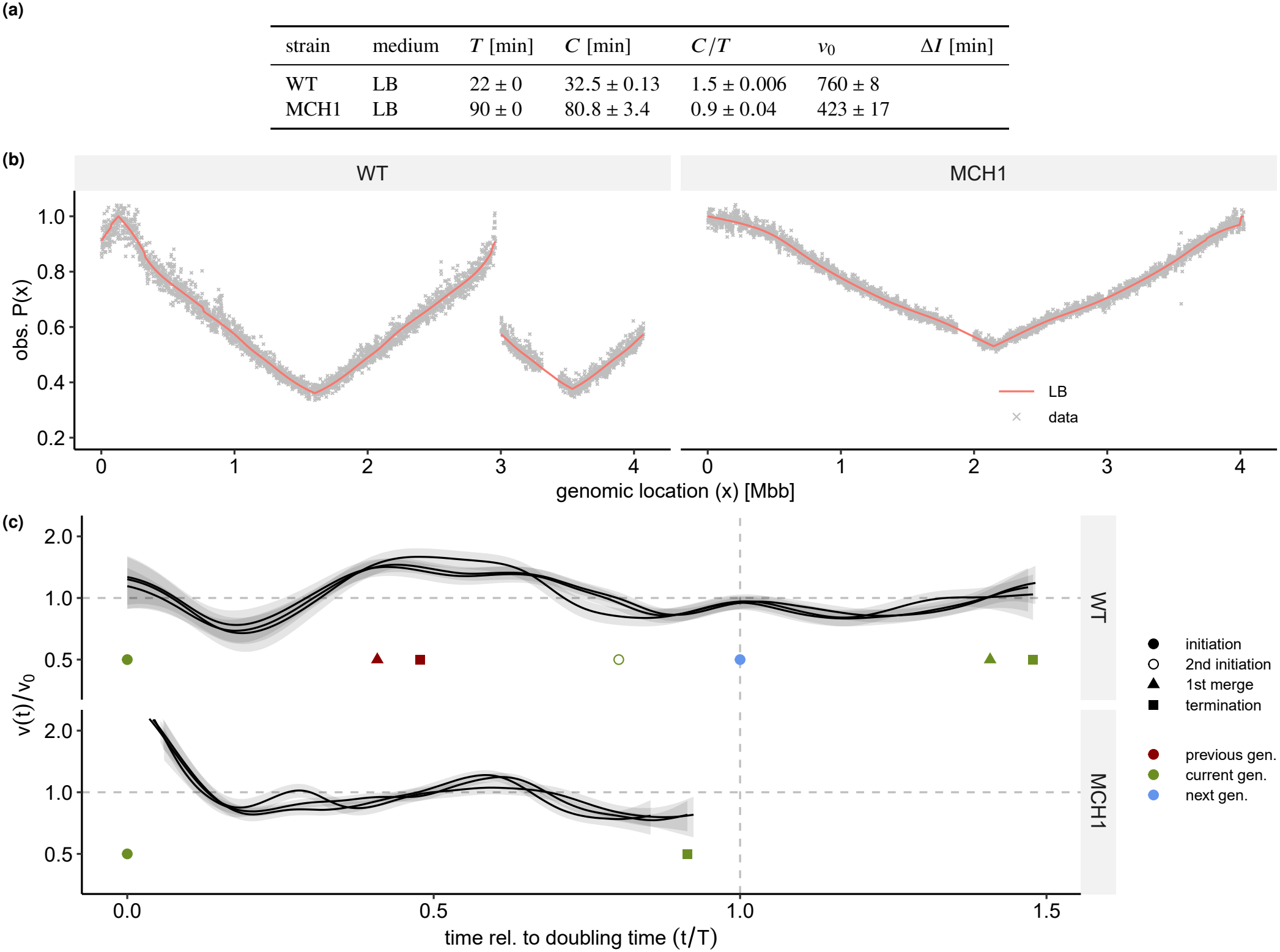
Estimated fork velocities for *Vibrio cholerae* data of (Huang et al., 2023). VeloGP results for *V. cholerae* WT and the fused-chromosome mutant *MCH1*, see Huang et al. (2023) for details.

**Figure S5:**
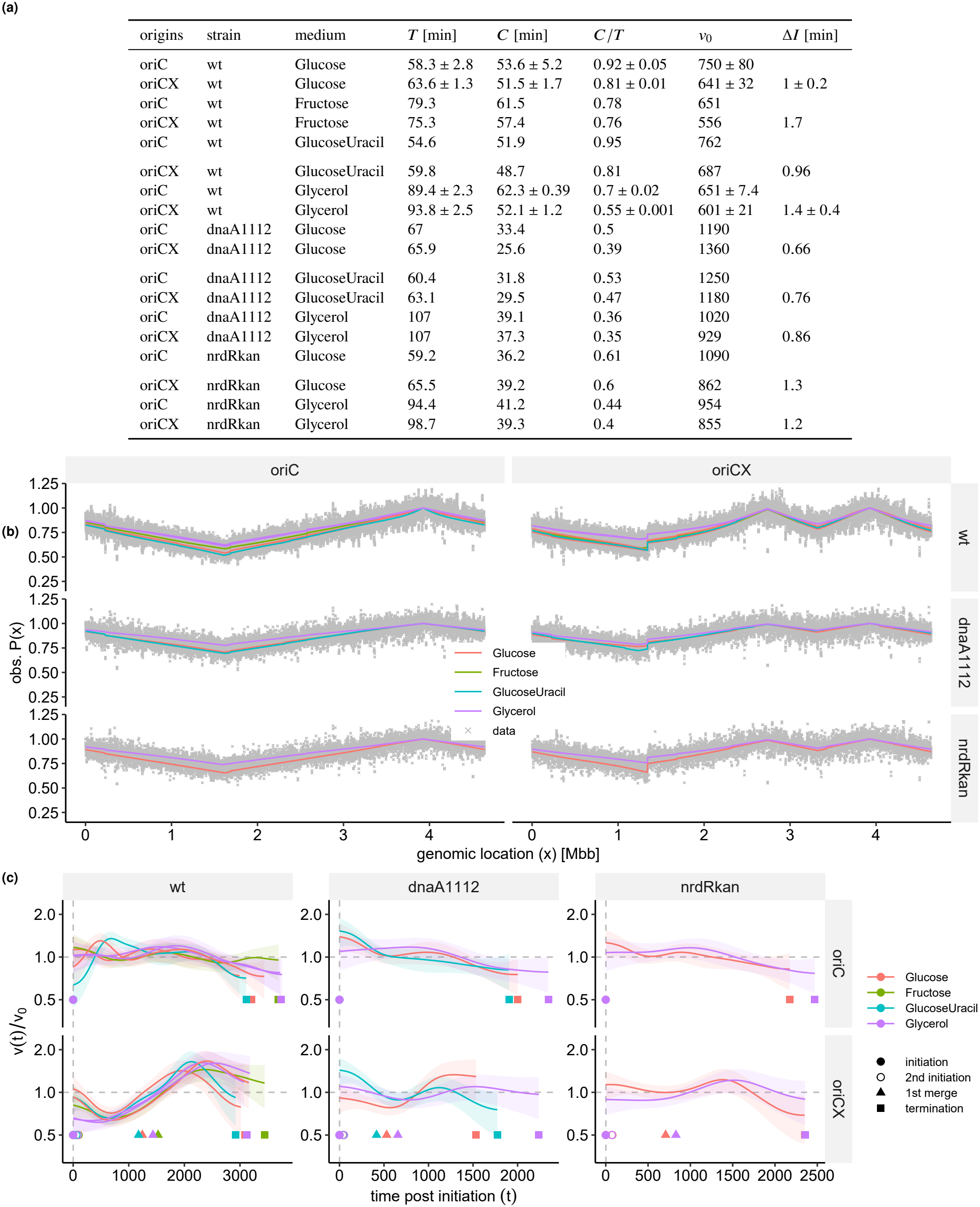
VeloGP results for the data of Skovgaard (2025). VeloGP results for *E. coli* WT and *+oriX* combined with delayed initiation (*dnaA1112*) or RNR overexpression (*nrdRkan*) in AB medium with different carbon sources, see (Skovgaard, 2025) for details. Ribbons indicate ± 2 posterior standard deviations.

**Figure S6:**
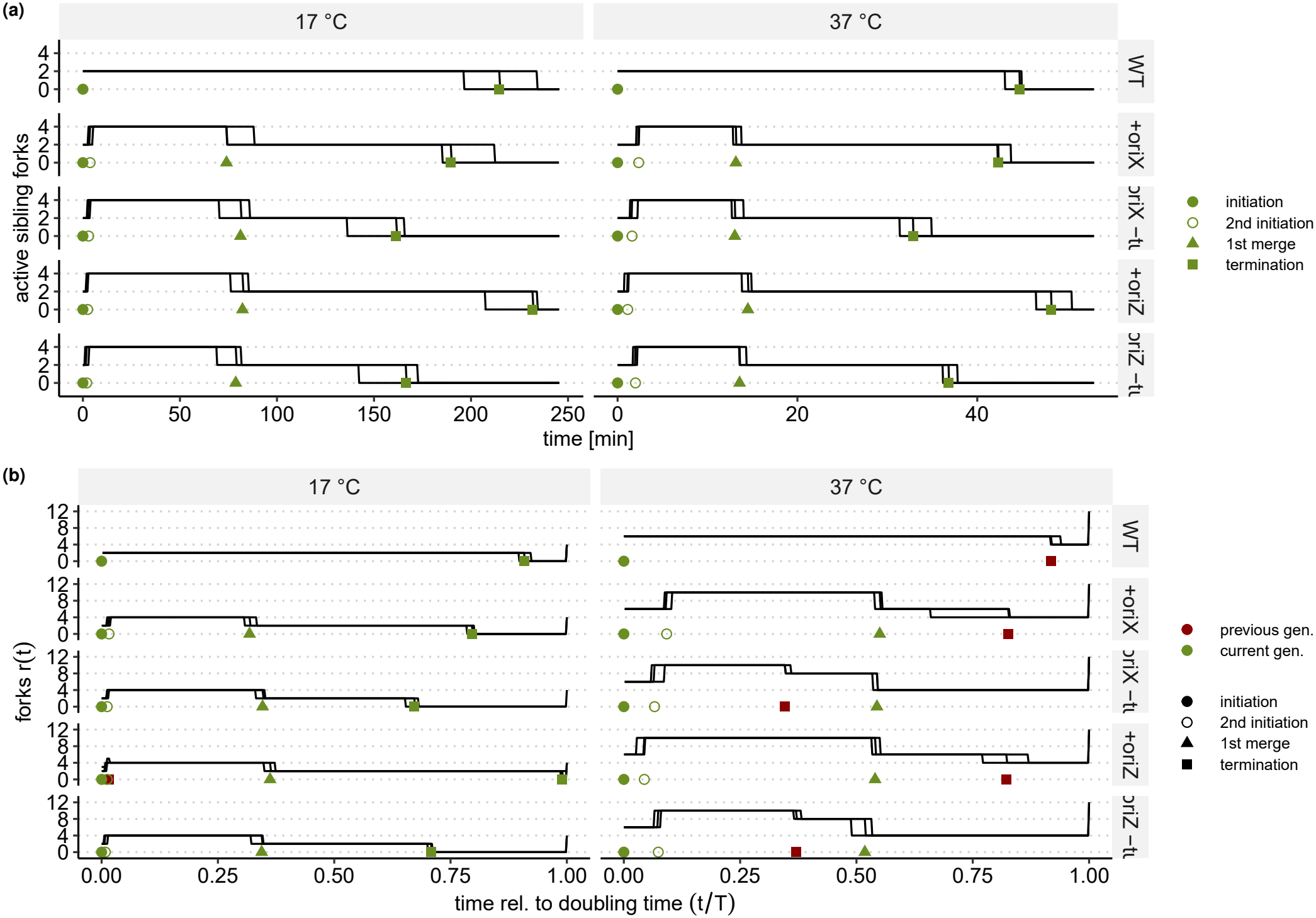
Number of replication forks in LB medium. **(a).** Number of active sibling forks *r*_sibling_ (*t*) during a single round of replication. **(b)** Number of active forks *r* (*t*) = ∑_*g*_2^*g*^ *r*_sibling_(*t* − *gT*) throughout the cell cycle.

**Figure S7:**
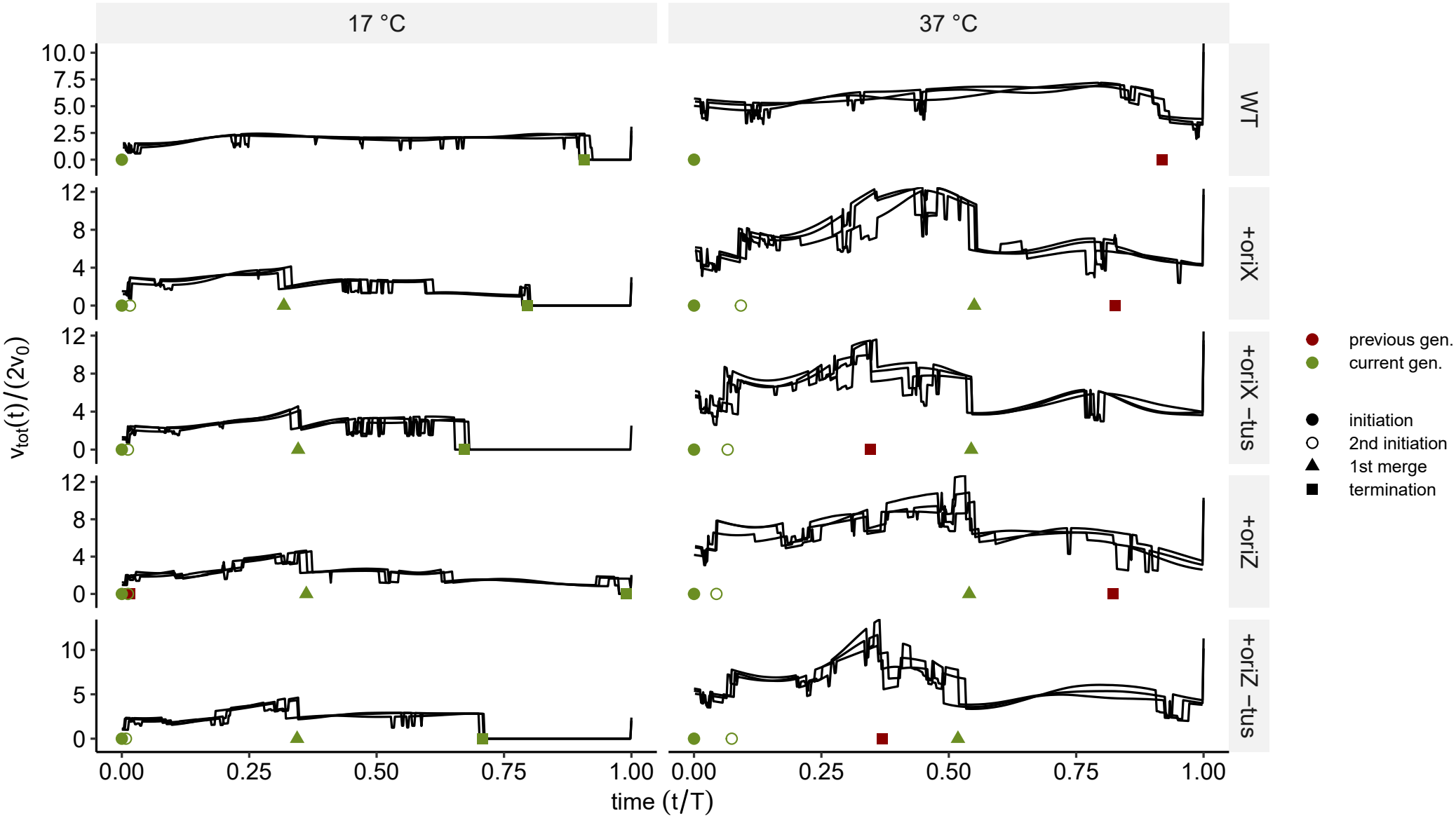
Total DNA synthesis rate in LB medium.

**Figure S8:**
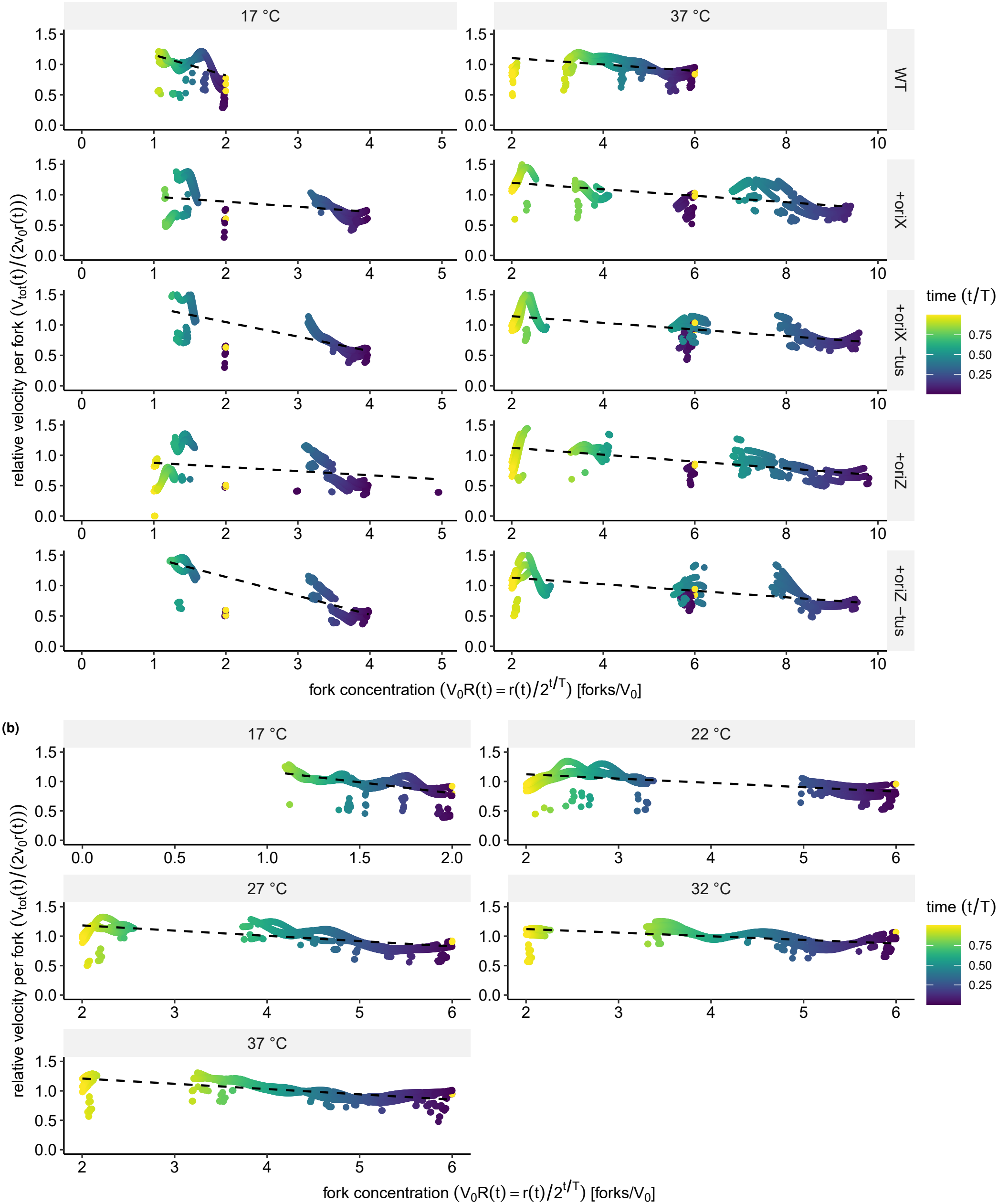
Fork speed vs. forks per volume in LB medium.

**Figure S9:**
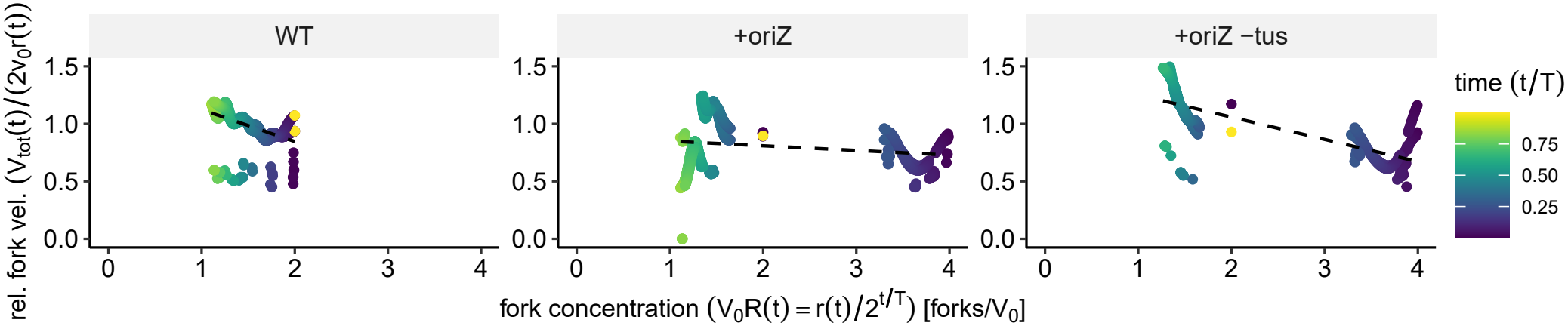
Fork speed vs. forks per volume in M9+Tris medium at 37^°^.

**Figure S10:**
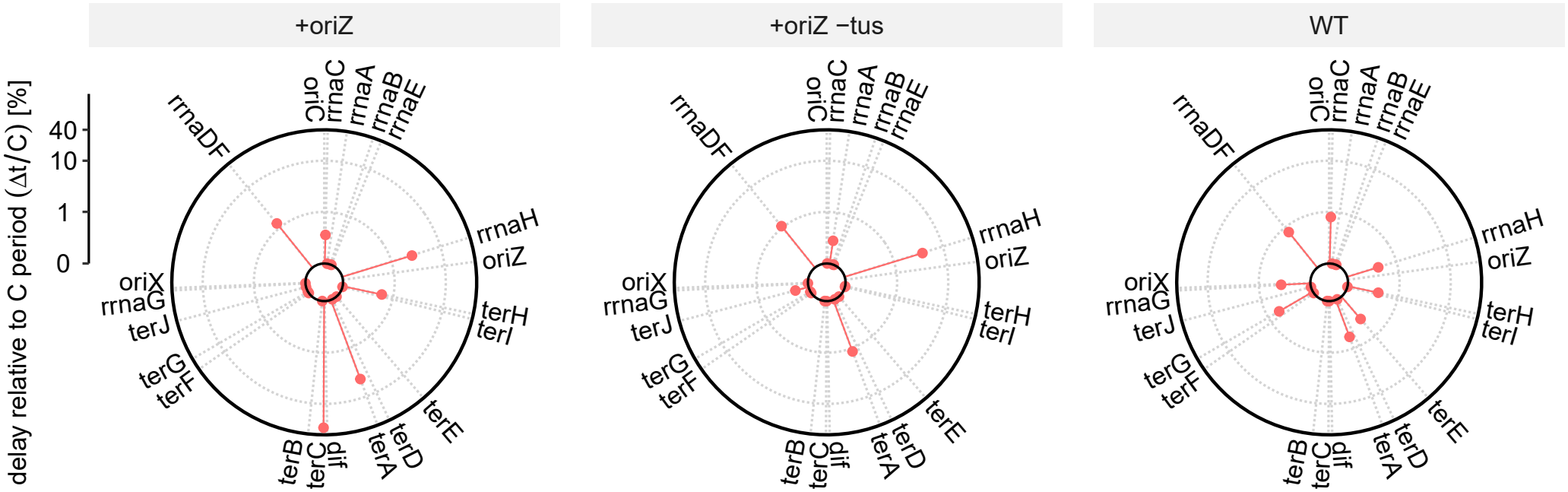
Replication stalls at rRNA genes and *ter* sites in M9+Tris medium at 37°C. Delays are expressed in percent of the total *C* period.

**Figure S11:**
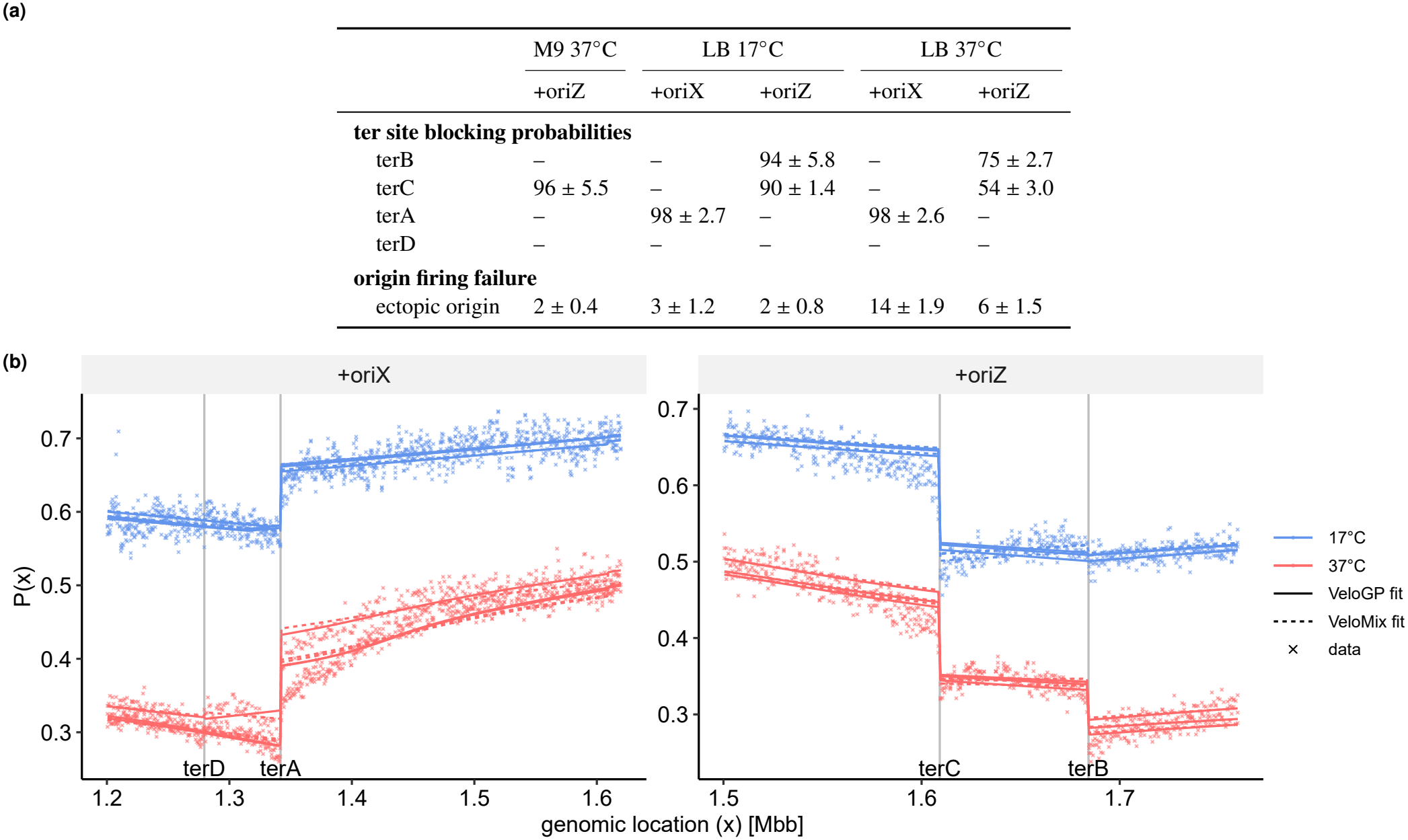
VeloMix results. Results of fitting a mixture model containing one component for every possible combination of firing and blocking events. **(a)**. Estimated probabilities of opposite-direction *ter* sites to capture forks, and of ectopic origins that fail to fire. **(b)**. DNA abundance observed in LB medium at 17°C and 37°C at the first pair of opposite-direction *ter* sites encountered by origins in *+oriX* and *+oriZ* mutants.

**Figure S12:**
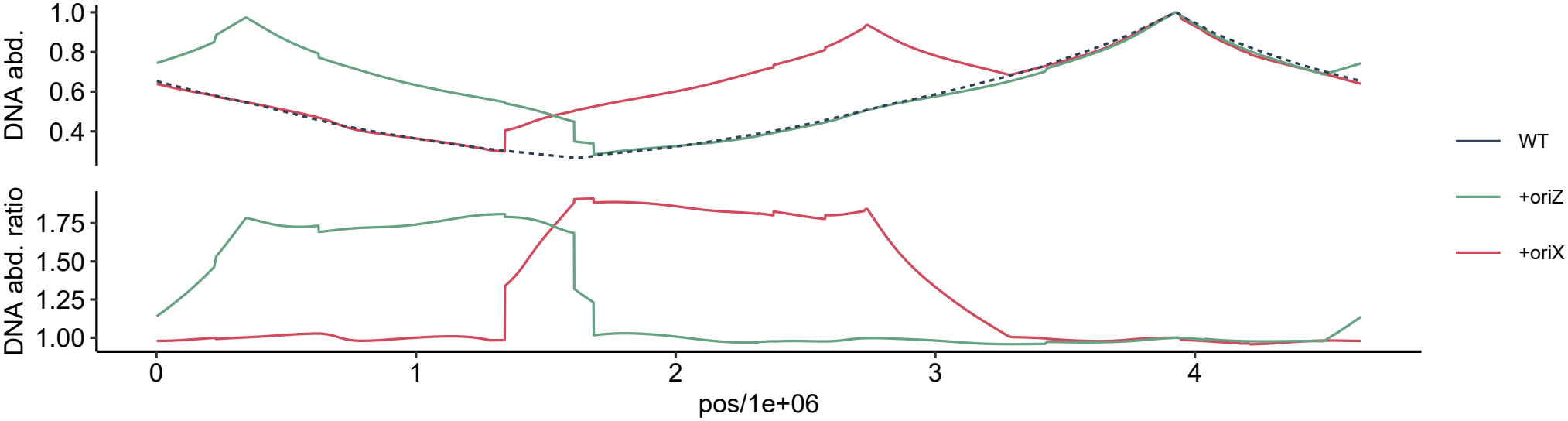
DNA abundance ratios between WT and ectopic origin mutants in LB medium at 37^°^ degree. (top). Average DNA abundance of the wild type and *+oriX* and *+oriZ* mutants in an exponentially growing population. **(bottom)**. Abundance ratio between *+oriX* respectively *+oriZ* mutants and the wild type.

## S1 The VeloGP model and algorithm

VeloGP extends the model detailed by Pflug et al. (2024) to include both temporal and spatial velocity modulations. VeloGP separates the two effects by assuming that *v* (*t, x*) = *v*_0_*h* (*t*) / *g* (*x*), and further that *g* (*x*) = 1 except at certain pre-determined locations where replisome stalls are expected to be frequent (see Methods). In the following, we describe the dynamical model of replisome dynamics underlying VeloGP (Section S1.1), its potential extension to the stochastic case (Section S1.2), general Gaussian process regression (Section S1.3), and the VeloGP estimation algorithm (Section S1.4).

### S1.1 The VeloGP model

We consider a genomic segment of length *L* stretching from one origin to the next. During replication, two forks *x*_1_, *x*_2_ thus operate on this segment, one initiated at position 0 and moving forward, and one at position *L* and moving backward. Forks are formed at Δ = (Δ_1_, Δ_2_) and move with time- and location-dependent absolute velocity *v* (*x, t*) = *v*_0_*h*(*t*)/*g*(*x*). Assuming deterministic replisome movement, the dynamics are thus governed by

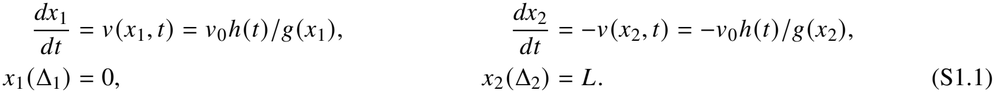

We now change variables to virtual coordinates 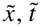 in which forks have uniform velocity *v*_0_,

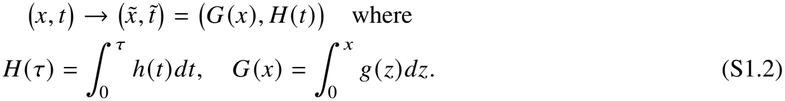

The initiation times are similarly transformed to virtual initiation times 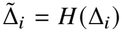. The deterministic constant-velocity dynamics 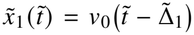 and 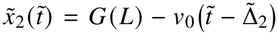 in virtual coordinates yield Eq. (S1.1) in physical coordinates.

#### DNA abundance

The DNA abundance of location *x* in a population growing exponentially with rate Λ is

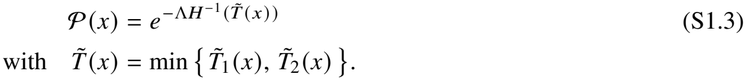

Here, 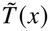 is the virtual time at which a location *x* on the considered segment is replicated, which is the minimum of the virtual times at which it is reached by the two forks,

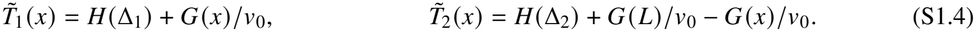

### S1.2 Possible extension to stochastic fork movements

The model can be extended to stochastic fork dynamics (see also (Pflug et al., 2024)), although this case is not currently implemented in VeloGP. To introduce stochasticity, we replace the deterministic, constant-velocity dynamics in virtual coordinates with a diffusion model,

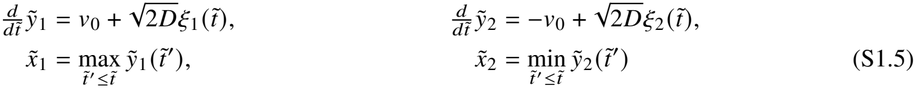

where 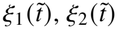 represents white noise. This yields for probabilities of the individual forks to reach position *x* by times τ the expressions

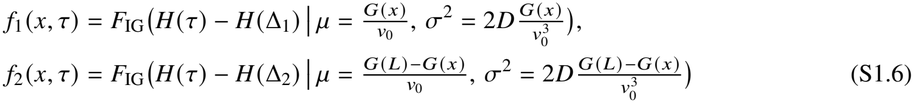

where *F*_IG_ (·|µ, σ^2^) is the CDF of an inverse Gaussian distribution with mean µ and variance σ^2^. The probability of location *x* to be already replicated by time τ is then

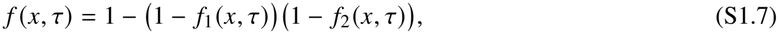

which can be interpreted as *x* being replicated by whichever replisome reaches *x* first. We call *f* (*x*, τ) the replication program. In the stochastic case, the DNA abundance can be computed by numerical integration of the expression

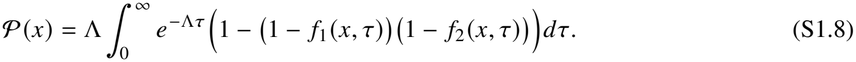

### S1.3 Gaussian Process Regression

We start with a brief summary of Bayesian regression and Gaussian process priors. These concepts are then applied to estimating *h*(*t*) and *g*(*x*) in the VeloGP model in subsection S1.4.

#### Bayesian regression

We consider a vector of points *x* = (*x*_1_, …, *x*_*N*_)^*T*^ and corresponding observed values *y* = (*y*_1_, …, *y*_*N*_)^*T*^ which are noisy observations of true values *f* (*x*) = (*f* (*x*_1_), …, *f* (*x*_*N*_)) ^*T*^. Our goal is to learn the function *f* from *x* and *y*. We denote with ℳ the set of all possible models, i.e. all possible functions *f* (*x*), regardless of the observations *y*. We assign to each function *f* a certain prior probability *p*_*f*_ (*f*), which usually depends on hyper-parameters Φ. Given a particular model *f*, *p*_*y*|*f*_ (*y*| *f*) denotes the conditional distribution of observations *y* given the true values *f* (*x*), which may also depend on the hyper-parameters. The Bayesian theorem allows us to compute the posterior probability of a model *f* given observations *y*,

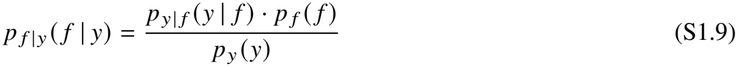

where *p*_*y*_ (*y*) =∫_ℳ_ *p*_*y*| *f*_ (*y* | *f*) *p*_*f*_ (*f*) *df* is the probability of observation *y* marginalised over all possible models.

#### Gaussian processes

A Gaussian process is a random function such that, for any *z* = (*z*_1_, …, *z*_*M*_)^*T*^, the distribution *f* (*z*) = (*f* (*z*_1_), …, *f* (*z*_*M*_))^*T*^ is Gaussian,

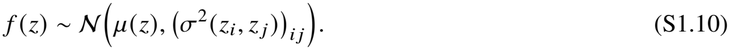

Here, σ^2^ (*z*_*i*_, *z*_*j*_) is called the covariance function of the process, and µ(·) the mean function, both of which may depend on the hyper-parameters. In Gaussian process regression, the prior probability of a model *f* is defined by a Gaussian process. For a model which takes values *f* (*x*) at points *x*, the prior probability is thus given by the Gaussian density

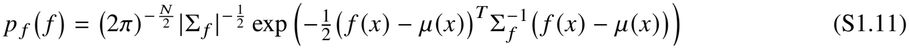

where Σ _*f*_ = (σ^2^(*x*_*i*_, *x*_*j*_ | Φ))_*i, j*_ ∈ ℝ^*N* ×*N*^ is the covariance matrix.

### Noise distribution

To complete the Bayesian model in Eq. (S1.9) we have to specify a noise distribution *p*_*y*| *f*_, i.e. a conditional distribution of observations given a particular model *f* = (*f* (*x*_1_), …, *f* (*x*_*N*_)) ^*T*^. For simplicity we assume that observations are Gaussian, meaning

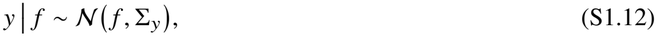

where the covariance matrix Σ_*y*_ may depend on Φ. The conditional probability of *y* given *f* is therefore again given by a multivariate Gaussian density,

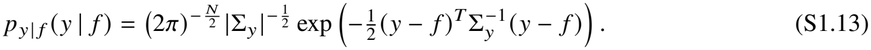

#### Gaussian process regression

By substituting Eqs. (S1.11) and (S1.12) into Eq. (S1.9) and omitting terms independent of *f* we obtain the posterior model distribution

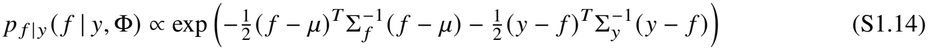

where we have introduced µ = (µ (*x*_1_), …, µ (*x*_*N*_))^*T*^. Collecting all *f*-dependent terms shows that the distribution is Gaussian with mean 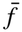 and covariance matrix Σ _*f* | *y*_,

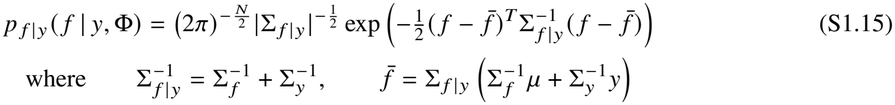

where the pre-factor was found by comparing with the general multivariate Gaussian. The Searle identity^1^ yields the convenient and numerically favorable form

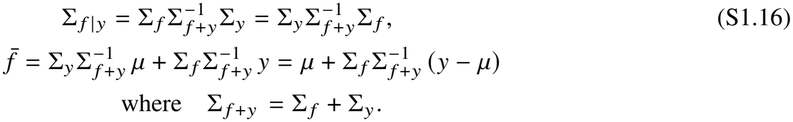

We note that Eq. (S1.16) takes the form of a weighted average of µ and *y* with matrix-valued weights Σ _*f*_ and Σ_*y*_. We may thus interpret the posterior mean 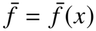 as the unbiased but noisy estimator *y* shrunken towards µ(*x*).

#### Predictive distributions

We now extend Eqs. (S1.15) and (S1.16) to describe the values predicted by the Gaussian process model *f* (*z*) at arbitrary points *z* = (*z*_1_, …, *z*_*K*_) ^*T*^. To this aim, we apply Eq. (S1.16) to the augmented vectors *x*^′^ = (*x*_1_, …, *x*_*N*_, *z*_1_, …, *z*_*K*_) ^*T*^ and µ^′^ = (µ (*x*_1_), …, µ (*x*_*N*_), µ (*z*_1_), …, µ (*z*_*K*_))^*T*^. Since we lack observations for *z*_1_, …, *z*_*K*_, we set *y*^′^ = (*y*_1_, …, *y*_*N*_, 0, …, 0) ^*T*^ and set the observation error of the unknown observations to some (large) value *s*. The augmented covariance matrices are then expressed by

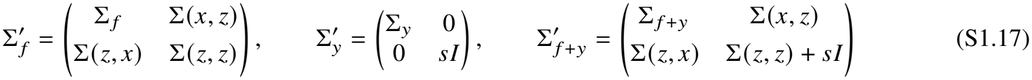

In the limit *s* → ∞, we find using the block matrix inverse^2^ that

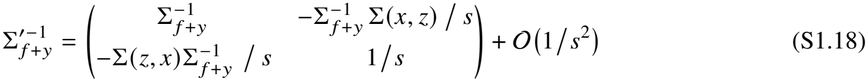

and by evaluating 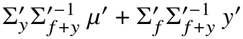 we obtain the sought prediction

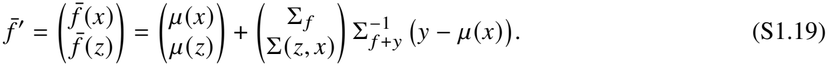

Note that 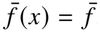, i.e. the prediction at the original points *x* agrees with Eqs. (S1.15) and (S1.16). Furthermore, the prediction 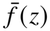 at the augmented points *z* is fully determined by 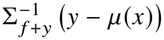. For the covariance matrix 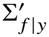 of 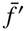 we similarly obtain^3^

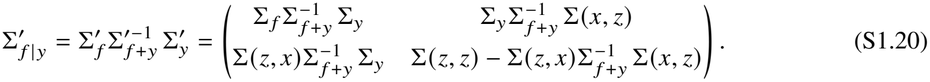

Again, the covariances of 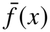 agree with Eqs. (S1.15) and (S1.16).

### S1.4 Velocity Inferrence

We now consider the problem of inferring general spatio-temporal velocity profiles *v* (*x, t*) = *v*_0_*h*(*t*)/*g*(*x*) from observations of *P*(*x*).

**The model**. We assume:

1. The population growth rate Λ is known
2. Abundances *y* = (*y*_1_, …, *y*_*N*_) were observed at *x* = (*x*_1_, …, *x*_*N*_).
3. The *y*_*i*_ have independent Gaussian errors with known variances 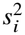.
4. The genome contains origins *o*_1_, …, *o*_*M*_ which fire at Δ = (Δ_1_, …, Δ_*M*_).
5. *g*(*x*) is piece-wise constant and equal to 1 except in specified regions:

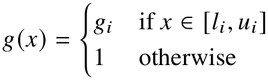

where *l*_*i*_, *u*_*i*_ for *i* = 1, …, *G* are known and *g* = (*g*_1_, …, *g*_*G*_) ≥ 1 unknown.
6. log *h*(*t*) is a Gaussian process with either squared-exponential covariance function

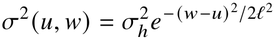

or Matérn covariance function

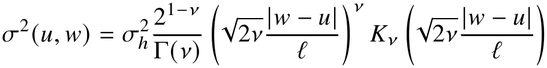

with fixed magnitude 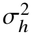, length scale *l* and (in the case of Matérn) smoothness ν of the covariance function. *K*_ν_ here denotes the modified Bessel function of the second kind.

To finitely represent *h*(*t*), we pick a sufficiently fine grid 0 = *t*_0_, *t*_1_, …, *t*_*K*_ and represent log *h*(*t*) as a vector ϑ = (ϑ_1_, …, ϑ_*K*_) = (log *h*(*t*_1_), …, log *h*(*t*_*K*_)). We thus assume the following piece-wise constant forms of *h*(*t*) and *g*(*x*),

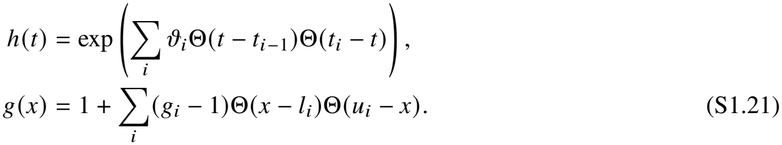

and the transform (*x, t*) → (*G* (*x*), *H*(*t*)) from physical to virtual coordinates introduced in section S1.1 thus takes the form

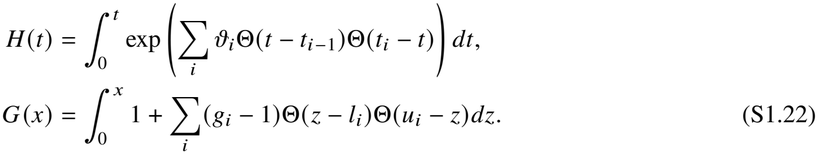

A realization *h* (*t*) (represented by a vector ϑ) of the Gaussian process together with the other model parameters *v*_0_, Δ, *g* defines the expected abundances observed at locations *x*_1_, …, *x*_*N*_ through the following non-linear function

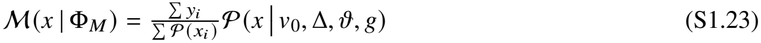

where the pre-factor serves to re-scale the model predictions to match the scale of the data. The function *P* is that from Eq. (S1.3) in section S1.1 applied to the two closest origins left and right of each position *x*. We can now proceed as in section S1.3. However, instead of the Gaussian process directly representing the conditional expectation of observations *y* as it did in Eq. (S1.12), we assume for the conditional distribution of observations given a realization of the GP and all model parameters that

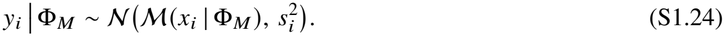

#### Posterior probability

The parameters that must eventually be determined are the model parameters Φ_*M*_ = (*v*_0_, Δ, ϑ, *g*) and the parameters Φ_*H*_ = (σ_*h*_, *l*) of the covariance function of the Gaussian process. For each of these unknowns, either a prior can be assumed, or they can be treated as hyper-parameters. We treat Φ_*H*_ as hyper-parameters, and assign priors to the parameters in Φ_*M*_. For the parameter ϑ which appears in *h* (*t*), the prior is supplied by the Gaussian process, i.e., Eq. (S1.11). For the *g*_*i*_ we impose exponential priors with mean γ_*i*_ on the *slowdown*, i.e. *g*_*i*_− 1; this corresponds to a LASSO-like regularization terms. We impose uniform priors on all other parameters on their respective domains ([0, ∞) or ℝ). We note that since the domain is unbounded, these priors are improper. Substituting these priors and the error model from Eq. (S1.24) into Eq. (S1.9) yields the non-normalized posterior log-probability

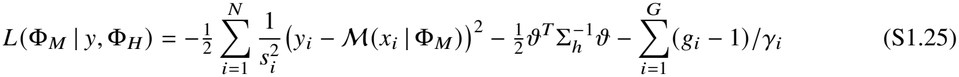

where terms that do not depend on Φ_*M*_ have been omitted. The matrix 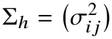 in Eq. (S1.25) denotes the prior covariance matrix with entries 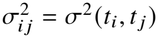.

Note that whereas the unknown normalization factor of the posterior was easily found in section S1.3 because the posterior distribution was Gaussian, the non-linearity of ℳ in Φ_*M*_ makes computing the normalization factor impractical here. We therefore cannot hope to find an analytical expression for the posterior distribution, or even its mean, as a function of *y*. We can, however, efficiently find the mode of the posterior distribution.

#### Maximum a posteriori (MAP) estimates

MAP estimates of the model parameters Φ_*M*_ and thus of *v* (*x, t*) = *v*_0_*h*(*t*)/*g*(*x*) are found by numerical maximization of the posterior log-probability *L* from Eq. (S1.25), i.e.

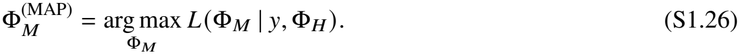

From 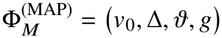 the temporal and spatio-temporal velocities

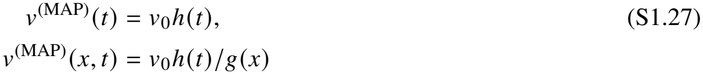

are then readily found by inserting ϑ and *g* into the definitions of *h*(*t*) and *g*(*x*).

#### Approximate posterior distribution

The full posterior distribution of parameters Φ_*M*_ can be found from Eq. (S1.25) numerically using MCMC. A Gaussian approximation of the posterior on ϑ (i.e. on *v* (*t*) = *v*_0_*h* (*t*)) can be found more efficiently by linearizing ℳ instead. We denote with ∇ℳ (*x* |Φ) the gradient (as a row vector) of ℳ with regards to the model parameters Φ_*M*_ evaluated at 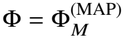. For small deviations ϕ from Φ we thus have

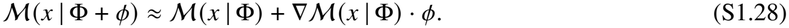

We now introduce some abbreviations. We write *m*_*i*_ = ℳ (*x*_*i*_ |Φ) for the model predictions, 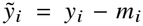 for the residuals, *dm*_*i*_ = ∇ℳ (*x*_*i*_ |Φ) for the gradient at *x*_*i*_, and *m* = (*m*_1_, …, *m*_*N*_) ^*T*^, 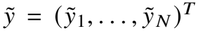 and *dM* = (*dm*_1_, …, *dm*_*N*_) ^*T*^ for the vectors/matrices containing these quantities in their rows. We also introduce the measurement covariance matrix 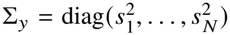, and the prior precision matrix 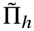. The latter, 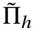, is simply the precision matrix 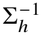 padded with zeros in rows/columns which do not refer to parameter ϑ such that if Φ = (…, ϑ, …) then 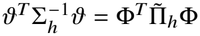. With this notation, the non-normalized posterior log-probability from Eq. (S1.25) becomes for small deviations ϕ from the MAP estimate Φ

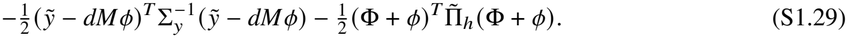

After expansion, regrouping using the fact that 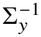 and 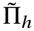 are symmetric we get

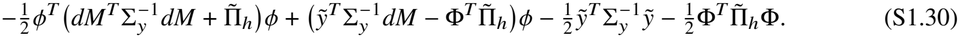

Since ϕ = 0 represents the MAP estimate, the derivative of the posterior log-probability with regards to ϕ must vanish at ϕ = 0, and the bracketed expression in (…) ϕ therefore be identically zero. After dropping all non-ϕ-dependent terms and recovery of the missing normalization factor by comparison with the general multivariate Gaussian density we obtain the normalized Gaussian posterior density

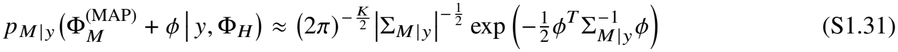

where Σ_*M*| *y*_ represents the posterior covariance matrix

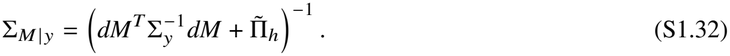

#### Credible intervals

From this approximately Gaussian posterior, a credible interval around the temporal velocity profile *v*^(MAP)^(*t*) is found via error propagation,

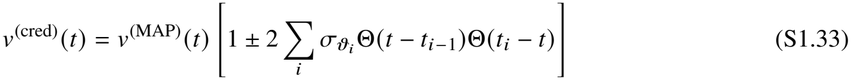

where 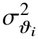 is the diagonal element of Σ_*M*| *y*_ that corresponds to the posterior variance of the *i*-th element of ϑ. We note that, to obtain sensible credible intervals, the parameter *v*_0_, while part of Φ_*M*_, must be omitted (i.e assumed constant) for the purpose of computing the matrix Σ_*M*|*y*_ from which the 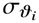 are extracted. The reason for this is explained in the following paragraph.

#### Note on the identifiability of *v*_0_ **and** *h* (*t*)

Without further constraints, the definition *v* (*x, t*) = *v*_0_*h* (*t*)/*g*(*x*) makes *v*_0_ and *h* (*t*) individually only identifiable up to a constant, even if *v* (*x, t*) is well-defined by the data. By adopting a prior on *h* (*t*) that penalizes deviations from 1, identifiability of the model is generally restored. However, it is still only the prior, not the data, that distinguishes different scaling choices of *v*_0_ and *h* that produce the same *v* (*x, t*). Therefore, the individual posterior variances of *v*_0_ and ϑ (the parameter defining *h* (*t*)) as estimated by Σ_*M*|*y*_ from Eq. (S1.32) will be determined solely by the variance of the prior, even if the data is highly informative about *v* (*x, t*). That *v* (*x, t*) is, in fact, well-defined by the data is reflected only by a large anti-correlation of *v*_0_ and ϑ. That anti-correlation, however, is not taken into account in Eq. (S1.33). Therefore, to avoid inflation of the computed credible intervals, *v*_0_ must be treated as fixed for the purpose of computing the posterior parameter covariances Σ_*M*| *y*_. This issue does not affect *g*(*x*) since we assume *g*(*x*) = 1 outside of pre-determined regions.

#### Representing ϑ for efficient numerical optimization

To prevent the finite distance between grid point *t*_*i*_ on which *h* (*t*) is discretized from affecting the results, this distance must be made small compared to the time-scale *l* of the covariance function. That, however creates multiple numerical issues. First, it makes Σ_*h*_ close to singular, and evaluating 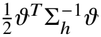 thus becomes numerically unstable. Secondly, it causes the entries of ϑ to be highly correlated, which makes methods based on gradient descent inefficient. VeloGP solves both issues by representing ϑ in an eigenbasis, meaning in a basis which diagonalizes Σ_*h*_. We further reduce the dimension of ϑ by dropping components corresponding to a small entry in the diagonal; this removes variations much faster than *l* which the prior would penalize very heavily anyway.

#### Stochastic optimization

The combination of fitting spatial and temporal source of velocity variations makes the likelihood surface quite rough; attempts finding the maximum a posteriori estimate 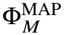 using deterministic gradient-based methods like BFGS typically get caught in local optima. We therefore use the following gradient-informed stochastic search procedure which starts by exploring the whole search space but as the perturbation strength is reduced zooms in on the most promising region.

1. Initialize estimate 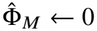
2. Initialize perturbation strength *s* ← 1.0
3. Initialize reject counter *r* ← 0
4. Perturb parameters 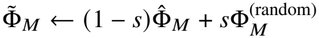 where 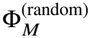 is randomly generated.
5. Optimize 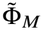 with L-BFGS
6. If 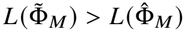, accept, i.e. 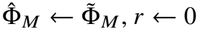. Otherwise, *r* ← *r* + 1
7. If *r* ≥ *R*_reduce_, reduce perturbation *s* ← *s*λ, set *r* ← 0. If afterwards *s* ≤ *s*_min_, stop.
8. Continue with step 4.

By default, *R*_reduce_ = 5, λ = 0.5^0.25^, *s*_min_ = 0.001.

## S2 RNR and Replication Kinetics

We consider a cell containing a pool of ribonucleotides (rNTs) which are reduced by ribonucleotides reductase (RNR) to deoxynucleotides (dNTs) and used for DNA strand synthesis by DNA polymerases (DNAPs). The activity of RNR is regulated allosterically by competitive binding of either ATP (binding rate 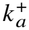, unbinding rate 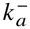) or dATP (binding rate 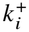, unbinding rate 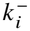) to the activation site, with only RNR-ATP being enzymatically active. The conversion of rNTs into dNTs by active RNRs is assumed to be reaction-limited, i.e. each active RNR converts *v*_*r*_ molecules/second independent of rNT and dNT concentrations. Strand elongation is assumed to be governed by Michaelis-Menten kinetics with constant *K*_*p*_ and maximal velocity *v*_*p*_. For simplicity, we do not distinguish between different different flavours of ribonucleotides respectively deoxyribonucleotides, and also not between mono-, di- and triphospates.

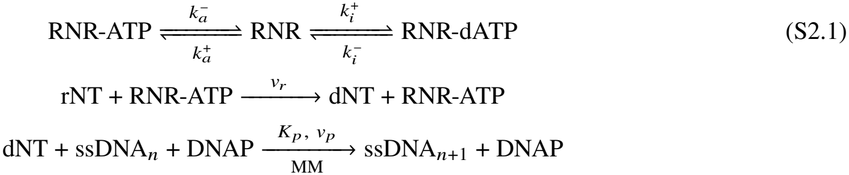

Denoting with *B* = [rNT], *a* = [dNT] the concentrations in a cell of volume *V* the equilibrium concentration *s* = [RNR-ATP] of active RNR is

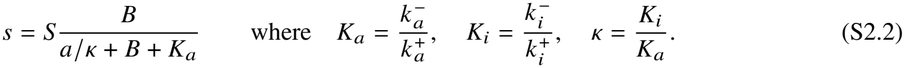

Since the rNT pool size *B* is typically large, we assume that the ATP dissociation constant is negligible in comparison (i.e. virtually all RNR has either ATP or dATP bound). This simplifies the concentration of active RNR to

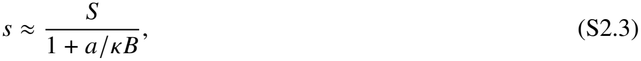

meaning for *a* ≈κ*B* half of all RNRs are in the active state. We have so far assumed that each RNR enzyme contains a single activation site. If *n* activation sites must bind ATP for the enzyme to be active, Eq. (S2.3) becomes

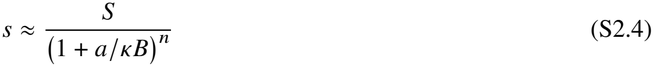

### Allosteric regulation is insufficient for long-term dNT pool stability

We now consider a cell with fixed RNR concentration *S*, fixed (large) rNT pool *B*, and an RNR enzyme with *n* allosteric activation sites. Without consumption of dNTs, the size of the dNT pool evolves according to

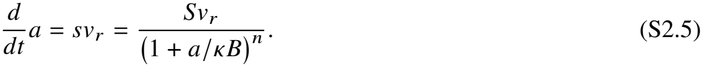

which assuming *a*(0) = 0 yields

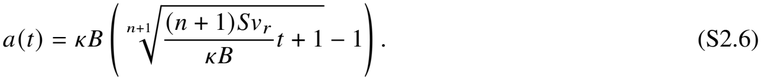

Despite the fact that the concentration of active RNR approaches zero, the dNT pool size *a* (*t*) thus grows increasingly slowly but unbounded, even in the case of multiple activation sites on the RNR enzyme. Additional regulation of RNR at the level of gene expression is thus required to ensure proper regulation of the dNT pool size.

### The dNT pool during replication

We now consider the dNT pool during active replication. As in Eq. (S2.5) the total rNT to dNT conversion rate is *sv*_*r*_, but dNTs are now consumed by strand elongation at a rate of *v*_*p*_*a* /(*a*+ *K*_*p*_) per DNA polymerase. The dNT pool size thus evolves according to

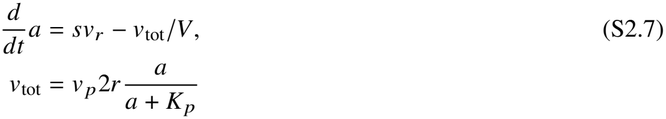

where 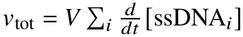 is the total strand elongation rate across the 2*r* active DNA polymerases in *r* forks. Note that since each replication fork synthesizes two strands, *v*_tot_ is *twice* the sum of the velocities of all active forks. The resulting steady-state 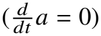 concentration of dNT in the cell is

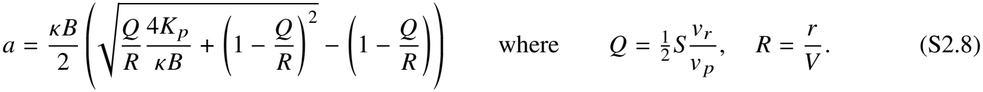

Here we have introduced the fork concentration *R* and the RNR capacity *Q*, defined as the fork concentration at which maximal dNT production and consumption rates are equal. The quantity *Q* /*R* thus represents the excess capacity at fork concentration *R*.

### Rate-limiting RNR (*Q*/*R* ≪ 1 and 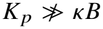)

If *Q*/*R* is small RNR is the rate-limiting enzyme. In this case, the square root in Eq. (S2.8) takes the form 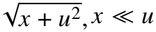, *x* ≪ *u*, and the approximation 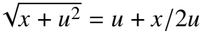 yields

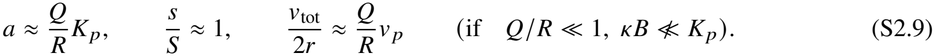

In this case, virtually all RNRs are active (*s*/ *S* ≈1) and strand elongation is substrate-limited (since *a* ≪ *K*_*p*_). As a consequence, the strand elongation rate (i.e. fork velocity) *v*_tot_/ 2*r* scales inversely proportional to the fork concentration *R*. The condition 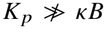, more specifically *Q* /*R* ≪κ*B* /*K*_*p*_, ensures that the rNT pool is large enough to activate virtually all RNRs.

### Excess RNR capacity (*Q*/*R* > 1 and 4*K*_*p*_/κ*B* < *Q*/*R*)

Here *Q*/*R* > 1 so the maximal RNR capacity exceeds the maximal dNT consumption by DNAPs. The square root in Eq. (S2.8) takes the form 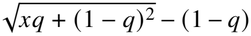. Per our assumptions 0 < *x* < *q* so that we may approximate as ≈ 2*q* + *x*/2 − 2 to find

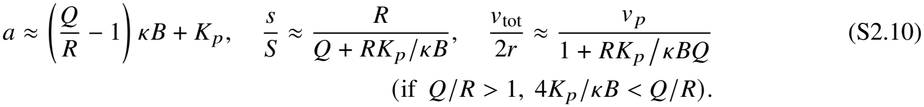

In terms of an effective Michaelis-Menten constant *K*_eff_, the relationship between the strand elongation rate (i.e. fork velocity) *v*_tot_/2*r* and fork concentration *R* is therefore

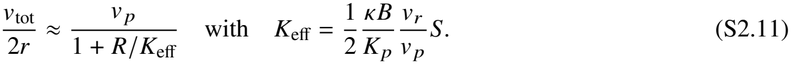

For *Q*/*R*≈ 1, the dNT concentration is around *K*_*p*_ meaning DNAP operates in an intermediate regime between being substrate- and reaction-limited. The single strand elongation velocity *v*_tot_ /2*r* decreases with increasing concentration *R* of active forks in this case. For *Q*/ *R* ≫1, the dNT concentration is ≈κ*BQ*/ *R* and the single strand elongation rate approaches the maximum *v*_*p*_ where it is independent of *R*.

## Footnotes

1 (*A*^−1^ +*B*^−1^) ^−1^ = *B* (*A* +*B*) ^−1^ *A*, Petersen & Pedersen, *The Matrix Cookbook* (2012), 3.2.5 (163), p. 19

2 ibid, 9.1.3, p. 46

3 Using that 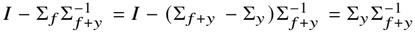

